# Peanut-specific IgE epitopes and cooperativity drive mast cell degranulation potency

**DOI:** 10.64898/2026.11.30.770275

**Authors:** Shilpa A. Joshi, Ramona A. Hoh, Monica Fernandez-Quintero, Emily Haraguchi, Alexander Stanford, Ziqi Feng, Grace Gibson, Johannes R. Loeffler, Paula van Tienen, Jelle Folkerts, Ji-Yeun Lee, Liel Cohen Lavi, Mindy Tsai, See-Ying Tam, Sayantani B. Sindher, Kari C. Nadeau, R. Sharon Chinthrajah, Stephen J. Galli, Andrew B. Ward, Sandhya Bangaru, Scott D. Boyd

## Abstract

Molecular understanding of factors contributing to IgE-dependent mast cell degranulation in peanut allergic patients is limited. IgE specific for 2S albumin peanut allergens, Ara h 2 and Ara h 6, is important for pathogenesis, but antibody titers do not predict clinical reactions. Using monoclonal antibodies from IgE-expressing allergic patient B cell clones, we identify combinations of epitopes that drive mast cell priming and allergen-triggered degranulation. Cryogenic electron microscopy structures of 17 patient-derived Fabs complexed with allergen define their epitopes, allergen engagement, and interactions with each other. For Ara h 2-specific IgE, inter-Fab angles, distances, and cooperativity are critical determinants of degranulation in human mast cell line functional assays. Further, Fab glycosylation is common in peanut-specific antibodies and can alter allergen specificity and affinity. These results indicate that IgE attributes, in addition to IgE concentration, determine peanut-driven mast cell degranulation magnitude and may contribute to human peanut allergy severity.

## Main Text

Despite the development of new therapeutic regimens, peanut allergy remains among the most common and severe of food allergies, with evidence suggesting that its worldwide prevalence is increasing (*1*). For 75-80% of pediatric patients (*2, 3*), peanut allergy persists into adulthood and impacts the quality of life with the real worry of accidental exposures, which occur annually in roughly 7-14% of all patients and cause anaphylaxis in 33-50% of cases (*1*). Serum IgE antibodies confer specificity for peanut allergens and program mast cells and basophils to release inflammatory mediators after allergen exposure. Allergen-specific IgE concentration alone is not an accurate predictor of the likelihood of a patient’s reaction severity (*4, 5*). One reason for this may be that some patients’ polyclonal IgE may contain clones that are more pathogenic than others (*4, 6*). Serological assays of allergen-specific IgE measure mixtures of unknown complexity and concentration with regard to distinct clonal IgE species. IgE and IgG_4_ epitope mapping by microarray immunoassays of linear allergen peptides has shown that the IgE and IgG_4_ expressed by peanut-allergic patients recognizes a broader range of linear epitopes on the major peanut allergen and 2S albumin protein, Ara h 2, compared to control subjects, and that the number of epitopes recognized by IgE is correlated with the severity of the allergy (*7, 8*), but does not address antibodies binding conformational epitopes.

Prior research has engineered tractable models of IgE-mediated mast cell or basophil degranulation, using chimeric antibodies with human IgE Fc (constant) regions joined to Fabs from mouse antibodies derived from animals immunized with dust mite allergen Der p 2 (*9*), or dinitrophenyl (DNP)-specific IgE monoclonal antibodies that bind either bivalent DNP-dsDNA molecules (*10*) or tetravalent DNP-hapten conjugates (*11*). These model systems demonstrated requirements for antibody affinity, epitope recognition, and natural or synthetic allergen size for degranulation of mast cell lines or basophils, but it is less clear how these results translate to patient-derived IgE mAbs sensitizing human mast cells to the major allergens in peanuts. Challenges in pursuing similar studies to define the mechanisms of clinical allergy in humans have included the rarity both of allergen-specific B cell clones and IgE-expressing B cells in circulation (*12–15*), as well as the need to determine the structures of the full conformational epitopes of sufficient numbers of native antibodies from peanut allergic patients.

The lack of structural data of patient-derived IgE antibodies bound to intact allergen proteins has begun to be addressed. Recent crystal structures of peanut-specific Fab molecules bound to Ara h 2, or its homolog, Ara h 6, have identified epitopes targeted by these antibodies (*16–18*). Prior structural studies used X-ray crystallography to analyze Ara h 2 and Ara h 6 complexes with Fabs, as these small allergens have been difficult to orient and analyze in cryogenic electron microscopy (cryo-EM) studies.

To better understand the properties of molecularly- and structurally-defined human IgE antibodies derived from peanut-allergic patients that confer maximal mast cell degranulation, we scaled up isolation of such antibodies from a large clinical trial cohort and characterized their epitope binding and affinity with native peanut allergens. We developed improved protocols to determine 17 cryo-EM structures of native human Fabs complexed with Ara h 2 and Ara h 6. The results identify numerous unreported conformational epitopes bound by patient IgE and IgG on these allergens. Different combinations of these IgE mAbs show marked differences in their ability to prime mast cells to degranulate upon peanut allergen exposure. This molecular dissection of IgE function shows that the major physical factors contributing to mast cell line degranulation by IgE clonal combinations are the geometry of IgE Fab arms bound to allergen, and whether or not the two IgE Fab arms show intermolecular cooperativity in binding to the allergen. Finally, many peanut allergen-specific antibodies also have Fab glycosylation that can alter their binding specificity.

### Peanut-specific mAb isolation and epitope mapping

Peripheral blood B cells isolated from participants in the POISED study of peanut-allergic individuals undergoing oral immunotherapy (ClinicalTrials.gov, NCT02103270) (*19*), confirmed with placebo-controlled double-blinded food challenge testing in all cases, were sorted using Ara h 2 tetramers with two different fluorophores to increase sorting specificity (*20*) (Fig. 1A). To further characterize Ara h 2-binding B cell clones and detect IgE isotype expression in clone members, we used additional PBMC-derived RNA samples from the same POISED trial participants from all study timepoints and conducted high-throughput DNA sequencing of immunoglobulin heavy chain (IgH) gene rearrangements (*21*) (Hoh *et al.*, manuscript in preparation). Monoclonal antibodies from members of B cell clones that were confirmed to contain IgE-expressing B cells were then produced as IgG1s and characterized to identify their epitopes, and then further studied to determine their cryo-EM structures and their function in allergen-specific IgE-dependent mast cell degranulation assays (Fig. 1A). A panel of 70 mAbs derived from 45 POISED peanut-allergic patients were expressed as IgG1 for binding characterization; 51 of 70 mAbs (72.9%) bound biotinylated natural Ara h 2 using biolayer interferometry (BLI); 18 of the 51 Ara h 2 binders (35.3%) also bound closely-related allergen Ara h 6 (59% amino acid identity) (*22*), while 3 of the original 70 were Ara h 6-specific (fig. S1A; table S1). Three previously identified Ara h 2-binding mAbs, PA12P3D08 (*23*) (D08) and 13T1 and 22S1 (*16*), were added for comparative analysis. The 54 clonotypes with confirmed binding to Ara h 2 or Ara h 6 encompassed 33 public clonotypes found in multiple POISED participants and 21 private clones found in individual participants (table S1).

**Fig. 1.**
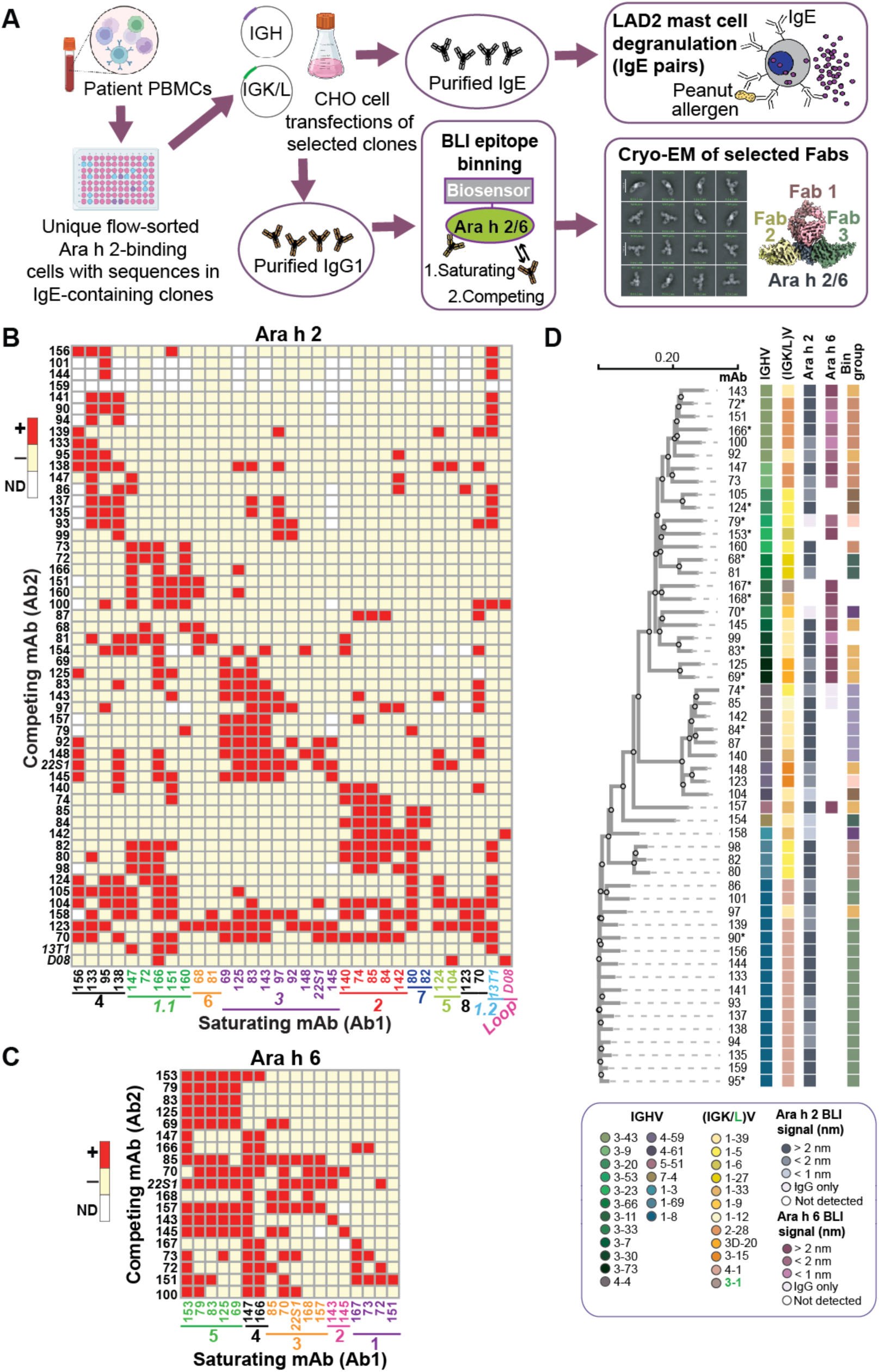
Peanut-allergic patient derived mAb epitope binning defines new binding groups. (**A**) Ara h 2-binding mAbs from POISED clinical trial patient PBMC samples were isolated and select mAbs were studied by BLI epitope binning assays (see fig. S1A and table S1), cryo-EM, and functionally in LAD2 human mast cell degranulation assays. (**B**) Shown is a heatmap for Ara h 2 epitope binning results for 33 saturating mAbs (x axis) with 54 competing mAbs (y axis). See fig. S1B for the saturating mAb subset. Binding inhibition is shown in red, normal binding is in yellow, and undetermined values are in white. 10 major epitope bins are shown by different saturating mAb name colors and lines (x axis). Italicized epitope bins are from previous studies (*16, 23*). (**C**) Shown is a similar epitope binning heatmap for 18 saturating mAbs (x axis) and 19 competing mAbs (y axis) binding to Ara h 6. (**D**) Dendrogram based on antibody HC amino acid sequence similarities generated using Clustal Omega multiple sequence alignment tool. The panel includes the GL V_H_ and V_L_ gene usage, BLI measurements of mAb reactivity to Ara h 2 and Ara h 6, and mAb competition binning group assignments [(B) & (C)].

We next grouped IgG1 mAbs into epitope bins by testing their ability to compete with each other for binding to Ara h 2 or Ara h 6 (Figs. 1B & 1C, respectively) in BLI label-free binding experiments, where high affinity mAbs with low off-rates were preferentially selected as the first mAb (saturating mAb) to bind to immobilized allergen (fig. S1A). Our results identified 10 epitope bins on Ara h 2 and five bins on Ara h 6 for human mAbs from IgE-expressing clones (Figs. 1B & 1C and fig. S1B). Five of the 10 Ara h 2 bins have been previously reported either from human IgE hybridoma studies or B cell clones for which IgE class switching was not described (*16, 17, 23*). A heavy chain amino acid sequence-based dendogram of 54 mAbs overlaid with Germline (GL) variable heavy (V_H_) and variable light (V_L_) chain usage, specificity to Ara h 2 and/or Ara h 6, and binning assignments revealed that GL V_H_ gene usage and epitope bins clustered together (Fig. 1D). This correlation also extended to specific V_H_/V_L_ paired usage: V_H_3-43/V_K_2-28, V_H_1-69/V_K_1-5, V_H_1-8/V_K_4-1, V_H_3-66/V_K_1-27, V_H_3-9/V_K_2-28, and V_H_3-20/V_K_1-5. Antibodies using V_H_4-4 clustered within the same bin, regardless of their light chain (LC) usage (Fig. 1D).

### Cryo-EM structures define Ara h 2 and Ara h 6 IgE-epitope landscapes

To further understand how these IgE clones recognize Ara h 2 and/or Ara h 6, we selected mAbs representative of epitope bins for cryo-EM structural analysis. For cryo-EM, Fabs generated by papain-digestion of recombinant IgG1 were combined in non-competing combinations and co-complexed with allergens. We determined the high-resolution structures for three Ara h 2-multi-Fab complexes (Fabs 68, 74, and 124 at 3.2 Å; Fabs 84, 95, and 166 at 3.6 Å; and Fabs 69, 72, and 90 at 3.5 Å) (Fig. 2; figs. S2 & S3; table S2) and three Ara h 6-multi-Fab complexes (Fabs 79, 166, and 168 at 3.4 Å; Fabs 72 and 83 at 4.1 Å; and Fabs 70, 153, and 167 at 3.9 Å) (Fig. 3; figs. S2 & S3; table S2). Additionally, molecular dynamics (MD)-refined models were generated for Ara h 2 with Fabs 83, 86, 94, and 133, guided by the resolved structures of Ara h 2-Fab 95 and Ara h 6-Fab 83. The affinities to Ara h 2 or Ara h 6 for mAbs with structural analysis are reported in table S3. Composite models of Ara h 2- and Ara h 6-reactive Fabs revealed seven different epitopes on each allergen, including four new antibody classes per allergen marked with asterisks (Figs. 2B & 3B). Previously established major epitopes include Ara h 2-specific Bin 2, targeted by 13T5 (*16*), and defined here by mAbs 74 and 84, which primarily use their HCs for binding with tolerance to variation in CDRH3 length (fig. S4), and Ara h 2-Ara h 6 cross-reactive Bin 1.1, targeted by mAb 23P34 (*16*), and here defined by mAbs 72 and 166 (fig. S5). Molecular details of these interactions are described in the fig. S4 and fig. S5 captions.

**Fig. 2.**
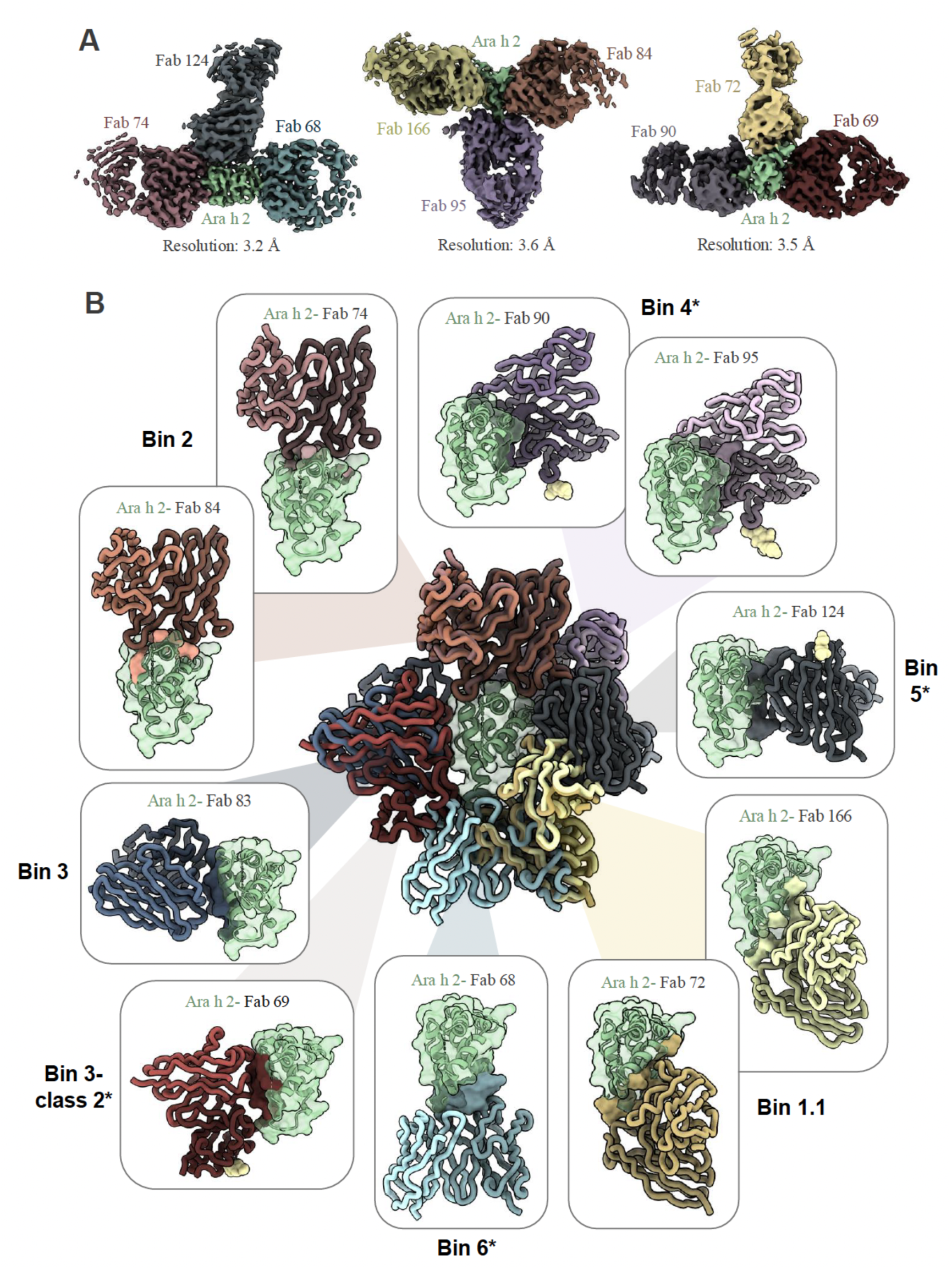
Structural analysis of Ara h 2-Fab complexes. (**A**) High-resolution cryo-EM reconstructions of three Ara h 2-Fab complexes with Ara h 2 shown in green. The density was filtered (hidden dust) for visualization clarity. (**B**) Composite atomic model of Ara h 2 bound to 10 Ara h 2-reactive mAbs including four mAbs (69, 83, 72 and 166) that exhibit cross-reactivity to Ara h 6. Fab variable domains are displayed as licorice models while Ara h 2 is represented as a ribbon structure within a transparent molecular surface and its loop containing a known repetitive epitope (*23*) is shown as a dashed line. Shaded regions delineate distinct epitope bins, including three overlapping antibody pairs (74-84, 90-95, and 166-72) within shared epitope groups. Novel epitope bins are marked with an asterisk. The Ara h 2–mAb 83 complex structure was generated through MD simulations using the experimentally determined Ara h 6–mAb 83 cryo-EM structure as a template. See figs. S2-S5 and tables S2 and S3 for additional related structure quality, epitope, and binding information.

**Fig. 3.**
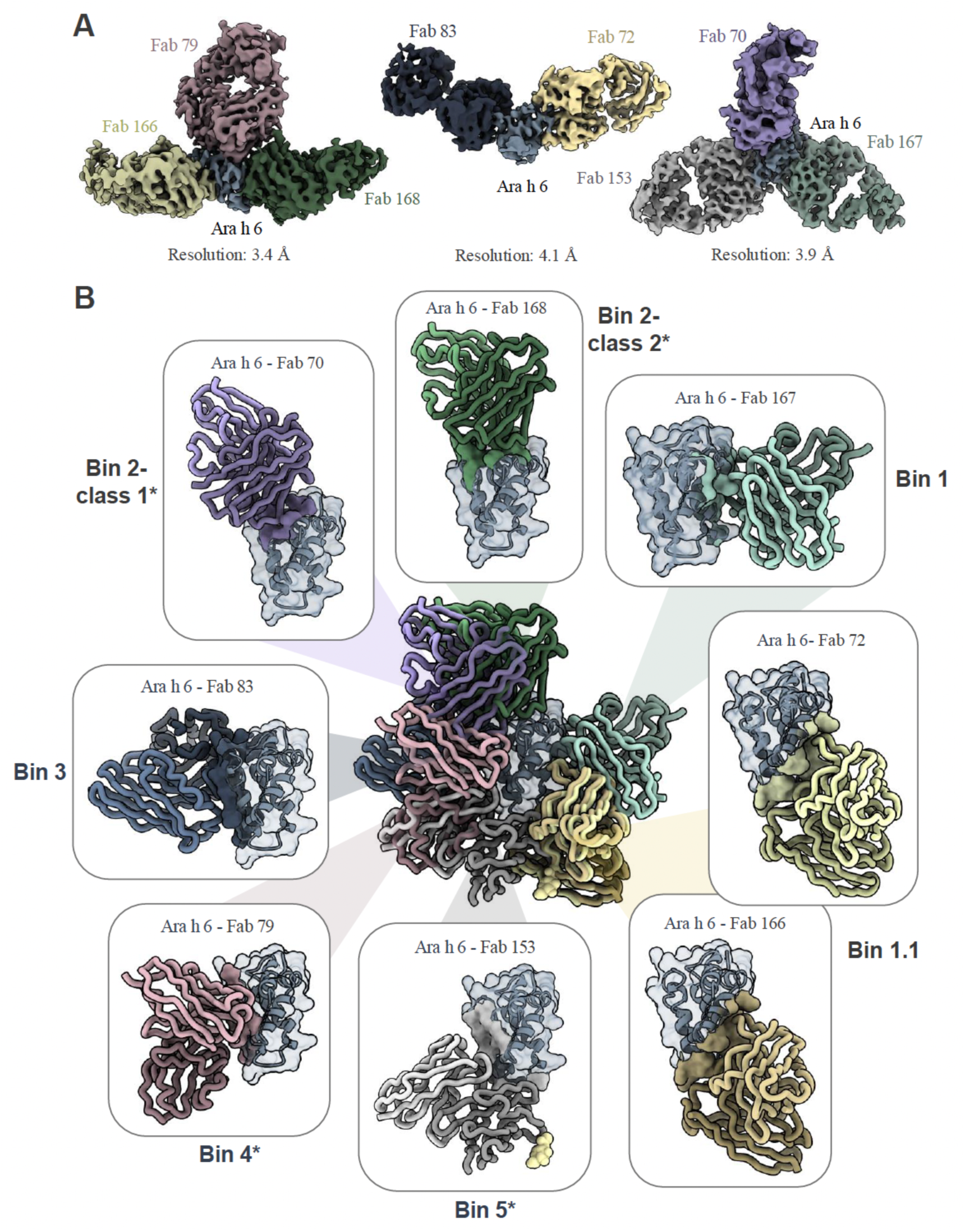
Structural analysis of Ara h 6-Fab complexes. (**A**) High-resolution cryo-EM reconstructions of three Ara h 6-Fab complexes with Ara h 6 shown in steel gray. The density was filtered for visualization clarity. (**B**) Composite atomic model of Ara h 6 bound to eight Ara h 6-reactive mAbs. Fab variable domains are displayed as licorice models, while Ara h 6 is represented as a ribbon structure within a transparent molecular surface. Shaded regions delineate distinct epitope bins, including one overlapping antibody pair (166–72) sharing an epitope group. Novel epitope bins are marked with an asterisk. For cross-reactive Fabs that also bind Ara h 2, the bin names from Ara h 2 are used here. Additional related structure quality, epitope, and binding information are in figs. S2, S3, and S5, and tables S2 and S3.

## Convergent and novel modes of Ara h 2 epitope recognition

### Convergent V_H_1-8/V_K_4-1 recognition defines a new Bin 4 epitope

The largest epitope bin comprising fifteen V_H_1-8/V_K_4-1-encoded mAbs represented public clones across multiple POISED participants (Figs. 1D & 4A). Structural analysis of Ara h 2 with Fabs 95 and 90, supported MD-relaxed models of Ara h 2 with mAbs 133, 86, and 94, and revealed a shared conformational epitope spanning residues 31-39 of α-helix 1 (α1), 97-101 (α3), and 111-118 (α4), herein designated Bin 4 (Figs. 4A & 4B; fig. S6A). All six complementarity determining regions (CDRs) engage Ara h 2, with binding driven by salt-bridge interactions with Ara h 2 (R31, R32, and R39), plus hydrogen bonding (Figs. 4A-4B & fig. S6A). Key contacts are mediated by largely conserved residues, including HC residues D33, K53, V96, and D97, and LC residues D27_D_ (Kabat numbering (*24*)), K30, E55, and Y92. Major salt bridge contacts are mediated by both GL-encoded residues (HC D33, and LC K30 and E55) and somatic hypermutation (SHM)-introduced residues (N53→K53; Y27_D_→D27_D_) conserved within this mAb cluster (fig. S6A). Despite distinct D-J gene rearrangements, these mAbs show identical CDR lengths and CDRH3 sequence convergence. Together, these findings define a distinct structural class with V_H_1-8/V_K_4-1-encoded epitope recognition, further refined by SHM, highlighting strong genetic and structural convergence onto this conformational epitope.

**Fig. 4.**
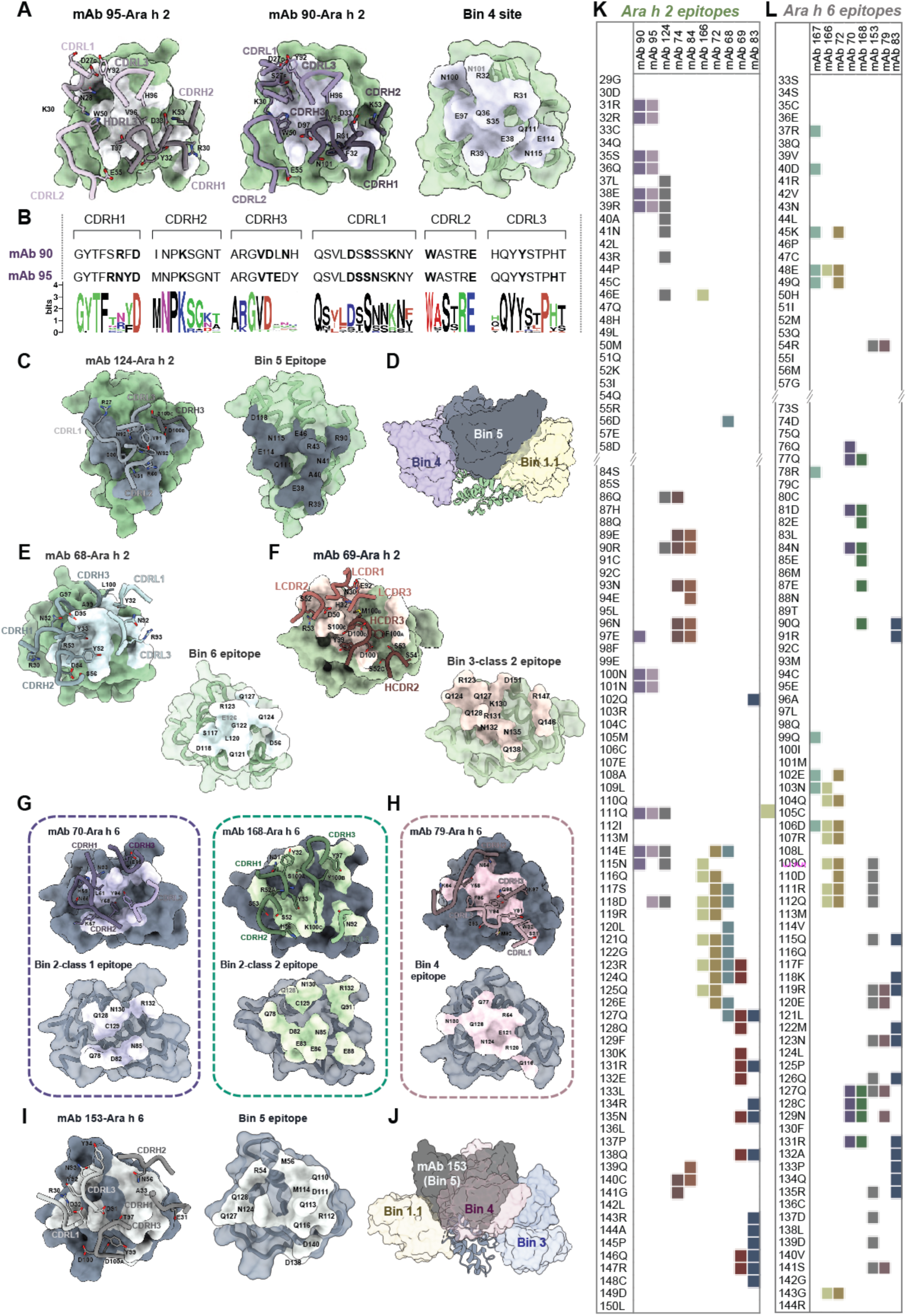
Cryo-EM studies define new Ara h 2 and Ara h 6 epitopes. Epitope and paratope features of the new binning groups are detailed here. Antibody HC and LC CDRs engaging Ara h 2 or Ara h 6 are shown as licorice models with displayed and labeled paratope side chains. Ara h 2 or Ara h 6 are shown as surface representations. (**A**) Bin 4 mAbs, 95 and 90, interact with Ara h 2 with epitope residues highlighted in purple. The composite Bin 4 epitope is on the right. (**B**) IMGT-assigned mAb 90 and 95 CDR amino acid sequences, with paratope residues in bold. A sequence logoplot generated from all Bin 4 mAbs illustrates CDR and paratope sequence conservation (Fig. S6a has related information). (**C**) Bin 5 mAb, 124, binds Ara h 2 with epitope residues highlighted in gray. (**D**) Surface representation of mAb 124’s variable domains (gray) bound to Ara h 2 (green ribbon). Bin 4 and Bin 1.1 Fab variable domains are overlaid to illustrate potential spatial overlap with Bin 5. (**E**) Bin 6 mAb, 68, binds Ara h 2 with epitope residues highlighted in light blue. (**F**) Bin 3-class 2 mAb, 69, interacts with Ara h 2 with epitope residues highlighted in red. (**G-I**), Paratope and epitope features of Ara h 6–specific mAbs. Shown are Ara h 6 engagement by (G) mAbs 70 (Bin 2-class 1) and 168 (Bin 2-class 2); (H) mAb 79 (Bin 4); and (I) mAb 153 (Bin 5). Similar information for mAb 167 is in fig. S7. (**J**) Surface representation of mAb 153’s variable domains (gray) bound to Ara h 6 (steel gray ribbon). Bin 1.1, Bin 4, and Bin 3 Fab variable domains are overlaid to illustrate potential spatial overlap with Bin 5. (**K**–**L**), Sequence plots showing epitope residues on Ara h 2 (K) or Ara h 6 (L) for each structurally characterized mAb. Regions corresponding to the hypervariable Ara h 2 DPYSPS loop (*23*) are not shown.

### Expansive Bin 5 epitope overlaps three major Ara h 2 epitope bins

Fab 124, an Ara h 2-specific V_H_3-20/V_K_1-5-encoded mAb, targets a novel epitope, Bin 5, positioned between three major Bins: 2, 4, and 1.1 (Fig. 2B). The conformational epitope spans residues L37-E46 (α1-2), R90 (α3), and Q111-D118 (α4) (Fig. 4C). Recognition involves CDRH3 and CDRL1-3, with key CDRH3 contacts through D100_B_ forming salt bridges and hydrogen bonds with R43, R90, and N41 of Ara h 2, while the LC contacts are primarily through salt bridge (R27 with D118), hydrogen bonding, and cation-π interactions. mAb 105 from the same donor also utilizes V_H_3-20/V_K_1-5 and shares main contacts including HC D100_B_, LC W32, R50, and N92 (fig. S6B). Interestingly, mAb 124 also interacted with mAb 74 (Bin 2) within the co-complex via conserved HC W99 (Fig. 2A). The Bin 5 epitope directly overlaps Bins 1.1 and 4, potentially enabling simultaneous blocking of multiple major epitopes (Fig. 4D).

### V_H_3-66/V_K_1-12 mAbs define Bin 6, which overlaps Bin 1.1

Antibodies 68 and 81 (V_H_3-66/V_K_1-27), which define a new Bin 6, compete with Bin 1.1 mAbs but exhibit a distinct profile. The Ara h 2-Fab 68 structure reveals an epitope spanning E114-Q127 (α4-α5 connecter loop) (Fig. 4E). Binding is primarily HC mediated with multiple salt bridges between R30, R53, and D95 with D118, E126, and R123, respectively. Despite engaging the same site via HC, mAb 68 and Bin 1.1 mAbs differ in Ara h 6 reactivity and binding orientation (approximately perpendicular). This affects LC positioning, enabling mAb 68 LC R93 to contact Ara h 2 D56 (α2 C-terminus), while bin 1.1 mAb 166 LC R27_E_ contacts E46 (α2 N-terminus) (fig. S5A).

### Cross-reactive Bin 3 mAbs have epitope footprint plasticity

mAbs 83 (V_H_3-30/V_K_1-39) and 69 (V_H_3-73/V_K_3D-20) define cross-reactive Bin 3 with overlapping footprints, but distinct epitope classes (Fig. 2B & 4F; fig. S6C). mAb 83 targets Ara h 2 α5 (Q127, R131, R134, N135, and Q138) and the C-terminal loop (R143-C148), with minor α4 contacts (fig. S6C, top left), similar to Bin 3 mAb 22S1 (*16*) (V_H_3-11/V_K_1-39). Notably, 22S1 inserts HC F103 into the positively charged pocket formed by α5 and the C-terminal loop (*16*), while mAb 83 places W98 into the same site, preserving critical cation-π interactions and demonstrating structural convergence (fig. S6C, top left). mAb 83-Ara h 6 binding involves conserved residues stabilized by salt bridges between LC E55, D31, HC E100_A_, and D54, with Ara h 6 R135, R91, R131, and R120, respectively (fig. S6C, top right). mAb 69 (new Bin 3-class 2) adopts different binding geometry, targeting R123-Q138 and Q146-D151 with LC D50 forming key salt bridges with Ara h 2 R123 and R131 (Fig. 4F). Cross-reactive mAb 16A8 (*17, 25*) adopts yet another binding mode leaning towards the α3-4 connector loop and the C-terminal loop with minimal α5 contacts, highlighting plasticity in targeting this conserved cross-reactive site (fig. S6C, bottom).

## Structural analysis of Ara h 6 epitopes

Cryo-EM analysis of five Ara h 6-specific antibodies identified four new conformational epitopes recognized by mAbs 70, 168, 79, and 153 (Figs. 4G-4I), while mAb 167 bound the known site B defined by mAb 13D9 (*17, 25*) (fig. S7). Both mAbs 167 and 13D9 use GL V_H_3-11/Vλ3-1, though CDR sequence variation may account for 13D9’s broader reactivity with Ara h 2. mAb 167 contacts α1-2 (R37-Q49), α4 (Q99-D106), and α3 (R78) using CDRL1-3 and CDRH3 (fig. S7).

mAbs 70 (Bin 2-class 1) and 168 (Bin 2-class 2) primarily use HC CDRs to target overlapping footprints converging on α3, the C-terminus of α5, and the end loop that consists of conserved residue stretches, Q128-R132 and Q72-N85, but exhibits distinct binding angles and competition patterns (Fig. 4G). mAb 168’s binding orientation enables additional α3–4 connector loop contacts (E88, Q91) producing a larger epitope footprint and potentially enabling increased affinity for Ara h 6 (K_d_ = 8.3 nM) (table S3). mAb 79 (Bin 4) recognizes α5 (Q116-N130), with additional α2 contacts (R54) driven by cation-π interactions between CDR aromatics (LC W32, Y91, Y94, F95, and HC Y58) and Ara h 6 (R120, R54) with additional polar contacts (Fig. 4H). Additionally, Fab 79 interacts with Fab 168 via HC T57-D28 in the co-complex structure (Fig. 3A). Lastly, mAb 153 (Bin 5) uses CDRH1-3 and CDRL1-3 to engage an extended epitope encompassing α2 (R54, M56), α4-5 connector (Q110, D111, R112), α5 (Q113-Q128), and the C-terminal loop (D140) (Fig. 4I). Recognition involves salt bridges (HC E31 with R112, and LC D32 and D91 with R120), H-bonds, and cation-π interactions. Notably, mAb 153 may interfere with Bin 1.1, Bin 3, and Bin 4 binding (Fig. 4J). Epitope footprints for mAbs in our study with cryo-EM structures or molecular models that bind Ara h 2 (Fig. 4K) or Ara h 6 (Fig. 4L) clearly reveal these mentioned distinct and overlapping regions.

### IgE inter-Fab angles and distances contribute to degranulation potency

Having structurally characterized this panel of patient-derived mAbs from IgE-containing B cell clones targeting various epitopes, we next tested the hypothesis that the structural features of Ara h 2 engagement by various IgE pairs could influence their capacity to degranulate mast cells. We initially postulated that pairs of IgEs that bound Ara h 2 epitopes with differing geometries or spacing could influence the extent of allergen-triggered mast cell degranulation, and thereby help explain heterogeneity in allergic responses. From the 54 Ara h 2-binding IgG1s tested in epitope binning experiments (Fig. 1B), we expressed 38 antibodies as human IgE mAbs, including three previously reported Ara h 2-binding mAbs (*16, 23*). For 30 IgE mAb pairs, we also determined inter-Fab angles and distances from their Fab-Ara h 2 cryo-EM structures (Figs. 2 & 5A). We then used a fluorescent beta-hexosaminidase effector release assay (*26, 27*) to measure allergen-induced degranulation of LAD2 human mast cells primed with different IgE mAb pairs. We added IgE mAb pairs from different epitope bins to sensitize the LAD2 human mast cells via binding to high-affinity FcεRI receptors, then stimulated the cells with purified Ara h 2, and quantitated beta-hexosaminidase release (Figs. 5B & 5C, purple). Stimulation with anti-IgE antibody was a positive control for degranulation triggered by IgE cross-linking, while PBS was a negative control (Figs. 5B & 5C, red or green, respectively). Mast cell degranulation percentages after Ara h 2 stimulation showed a prominent inverse correlation with IgE inter-Fab angles (R = 0.57) (Fig. 5B, purple). Ara h 2-stimulated degranulation values for inter-Fab angles less than 120° were significantly higher than those from IgE pairs with inter-Fab angles greater than 120° (p = 0.01; one-way ANOVA to test the two groups). Degranulation with the anti-IgE positive control showed no dependence on inter-Fab angles (R = 0.18) (Fig. 5B, red) and the negative control PBS buffer did not cause degranulation (Fig. 5B, green). Similarly, Ara h 2-stimulated degranulation was inversely correlated with inter-Fab distances (Fig. 5C) and Ara h 2-stimulated degranulation values for IgE pairs with inter-Fab distances less than 56 Å were significantly greater than pairs with distances greater than or equal to 56 Å (p = 0.009; one-way ANOVA to test the two groups). Smaller inter-Fab angles closer to 90 degrees and shorter inter-Fab distances enhanced LAD2 degranulation and appear to be determinants of mast cell priming potency. These data from human allergic patient-derived IgE antibodies during peanut allergen stimulation implicate geometric constraints of FceRI engagement and activation on the LAD2 human mast cell cytoplasmic membrane as important for degranulation.

**Fig. 5.**
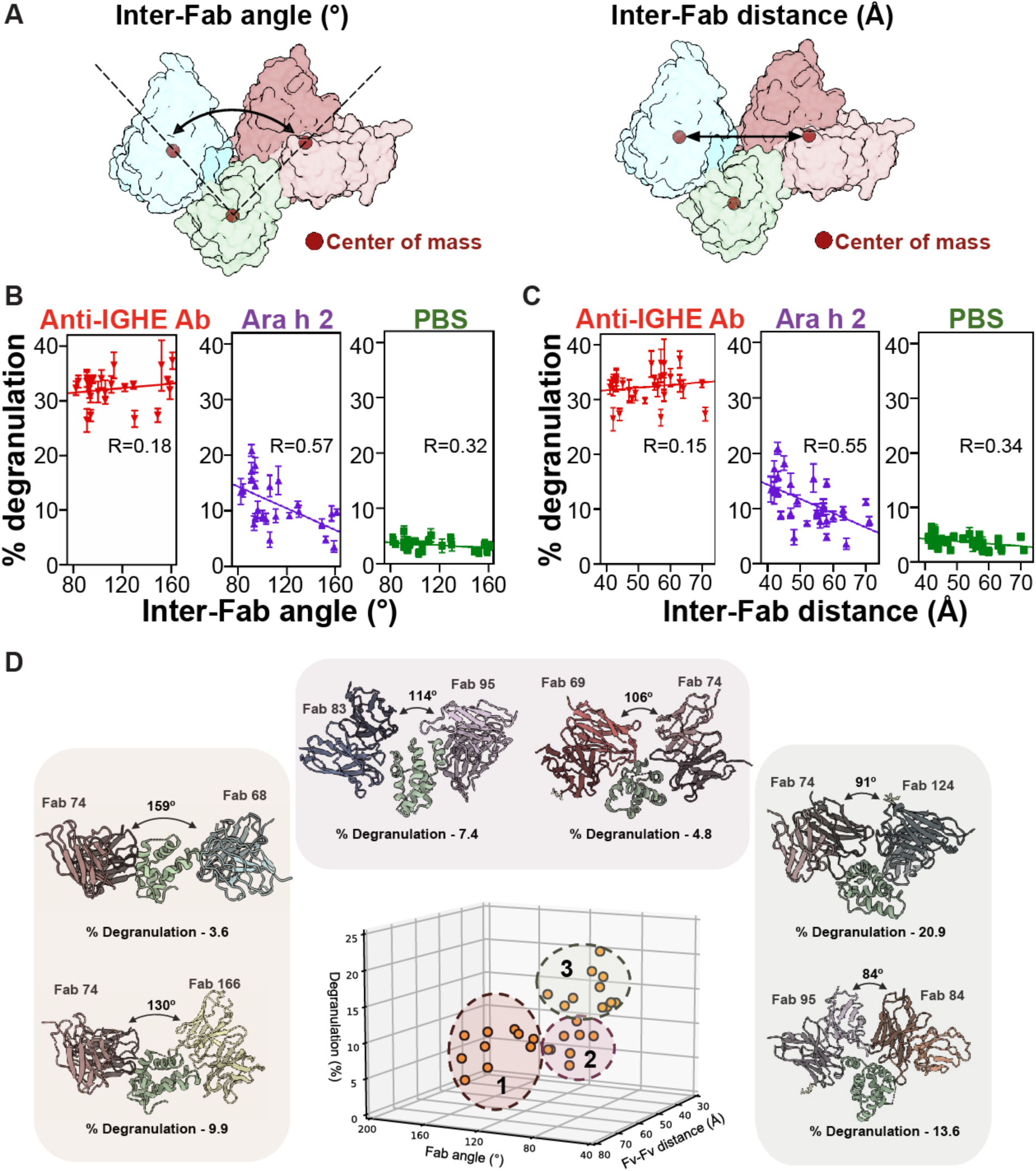
Inter-Fab angles and distances inversely correlate with degranulation. (**A**) Inter-Fab angles and distances were determined by generating models for various Fab combinations using resolved cryo-EM structures. The distances and angular measurements were performed with centroids (center of mass) calculated for Fab Fv regions and the allergens. (**B**) Plotting degranulation values against inter-Fab angles reveals an inverse correlation only with Ara h 2 stimulation (purple) and not with controls. (**C**) A similar inverse correlation is found when degranulation is plotted against inter-Fab distances. (**D**) When the degranulation percentages (y-axis) were plotted against inter-Fab angles (x-axis) or distances (z-axis), the data formed three clusters.

To further examine potential mechanisms for the functional differences between tested IgE pairs, we plotted Ara h 2-induced degranulation for all the analyzed IgE pairs against both inter-Fab angles and distances (Fig. 5D). The IgE pairs fell into three distinct clusters. Cluster 1 comprised IgE pairs with inter-Fab angles above 120° with uniformly low degranulation levels under 10%. However, IgE pairs with inter-Fab angles below 120° separated into 2 different functional clusters, clusters 2 and 3 that induced degranulation levels below or above 10%, respectively. This implied that there were other structural or biophysical factors that could influence the extent of degranulation mediated by IgE pairs with small inter-Fab angles.

### Inter-Fab cooperativity can enhance binding and degranulation

Combining the mast cell functional data and Fab-allergen complex structures, we evaluated whether, given the dense epitope mapping on Ara h 2’s surface, Fabs that bound Ara h 2 epitopes in close proximity to each other might interact with each other and influence each other’s allergen binding. Cooperative binding of antibodies has been described in promoting neutralizing responses to bacterial (*28*) and viral antigens (*29*). In the context of allergy, cooperativity could represent an additional molecular mechanism enhancing their ability to induce mast cell degranulation. Indeed, analysis of high-degranulating IgE pairs in cluster 3 identified mAb pair 124-74, which shows prominent inter-Fab interactions (Fig. 6A), as the most potent degranulating pair within cluster 3. Fab 124 binding to Ara h 2 was unusual, in that Fab 124-Ara h 2 complexes were not detected when Fab 124 was combined with Ara h 2 and many other Ara h 2-binding Fab partners for cryo-EM studies. However, in the presence of Fab 74, Fab 124 formed stable complexes with Ara h 2, enabling determination of a high-resolution structure (3.2 Å) of the complex (Figs. 2A & 6A). This cooperative engagement of Ara h 2 is primarily mediated by HC W99 on Fab 124, which forms hydrophobic (G26) and polar interactions (S28, N76) with Fab 74’s HC. Notably, mAb 124 paired with mAb 84, another V_H_4-4-encoded Bin 2 mAb with an epitope highly similar to that of mAb 74, also exhibited high degranulation potency (17.2% LAD2 degranulation). This enhanced degranulation mediated by mAb 124 with Bin 2 mAbs was associated with improved binding of Fab 124 to Ara h 2 in the presence of Fabs 74 or 84, as measured by BLI (Fig. 6B, top). Fab 124’s K_d_ for Ara h 2 (114 nM) improved by roughly 100-fold in the presence of Fab 74 (0.97 nM) or Fab 84 (0.76 nM), due to both a 10-fold higher on-rate (k_on_) and 10-fold lower off-rate (k_dis_) (Fig. 6B, bottom). Efficient LAD2 mast cell degranulation was only observed when mAb 124 IgE was paired with either IgEs 74 or 84 (Fig. 6C). Importantly, both mAb 84 and mAb 124 were derived from the same peanut-allergic participant in the POISED study, supporting the potential for these interactions to have occurred *in vivo* (table S1).

**Fig. 6.**
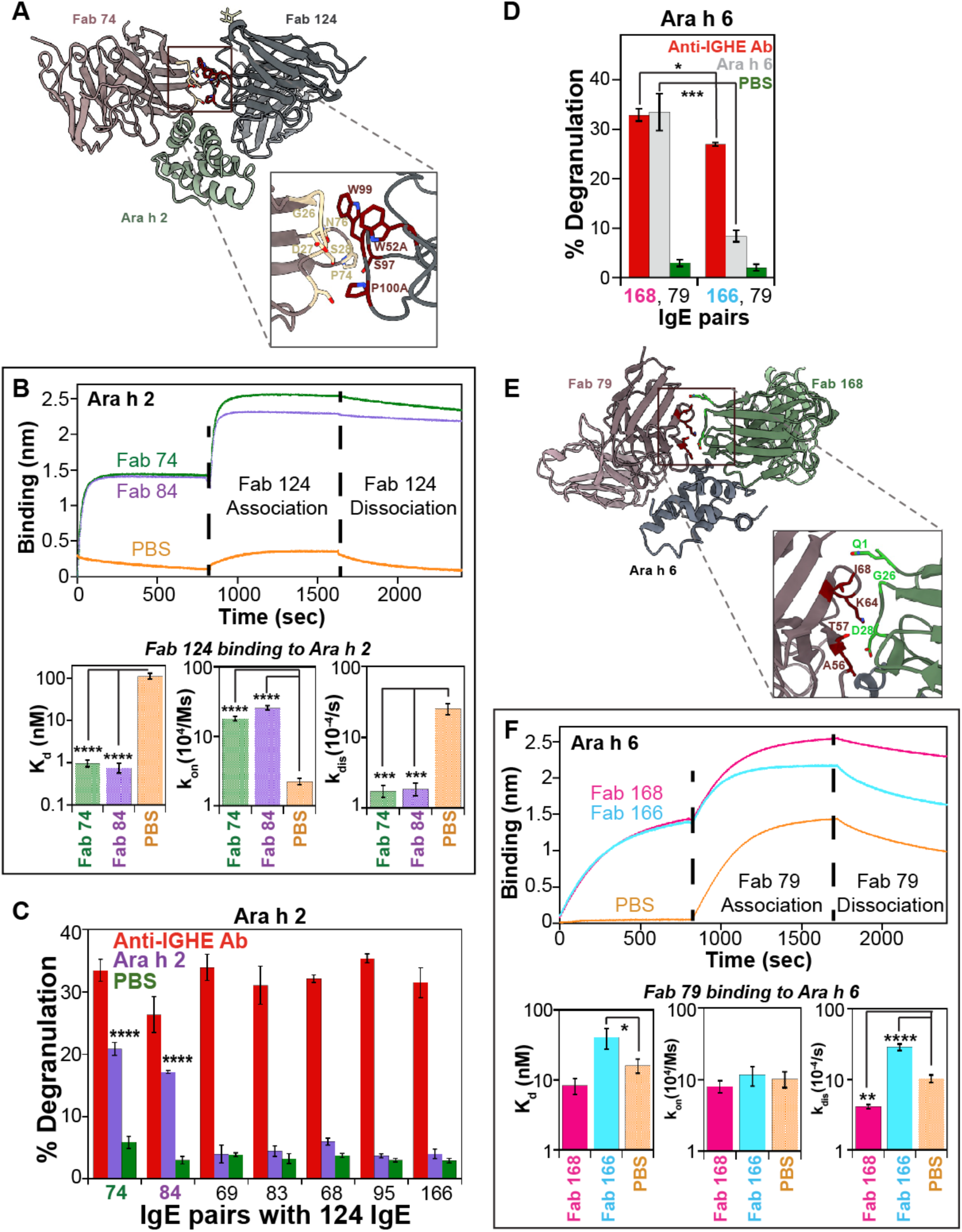
Inter-Fab cooperativity can promote allergen binding and degranulation. (**A**) Cryo-EM structure of Ara h 2 bound to Fabs 124 and 74 with the highlighted region displaying interactions at the interface between the Fabs. (**B**) Compared to when Fab 124 bound Ara h 2 alone (orange), its binding to Ara h 2 was greatly promoted by Fab 74 (green) or Fab 84 (purple) binding first (top). Fab 124’s Ara h 2 binding affinity improved by roughly 100 fold (p<0.0001), due to both a higher k_on_ rate (p<0.0001) and a lower k_dis_ rate (p<0.001) (bottom). One-way ANOVA with a Dunnett’s post hoc test was used to test values compared to PBS (n = 5 to 7). (**C**) IgE pairs with mAb 124 and mAbs 74 or 84 lead to LAD2 human mast cell degranulation with Ara h 2 stimulation, unlike with the other non-cooperative IgEs (mAbs 69, 83, 68, 95 or 166) (p<0.0001 for mAb 74 or 84 compared to the non-cooperative mAbs). One-way ANOVA with a Tukey’s HSD post hoc test was used with the Ara h 2 degranulation data (n = 5 to 12). (**D**) LAD2 degranulation with Ara h 6 stimulation is also notably enhanced with an IgE pair containing mAbs 79 and 168, compared to a pairing with mAb 166 (p<0.001 (***)). One-way ANOVA with a Tukey’s HSD post hoc test was used here (n = 4 or 6; p<0.05 (*)). (**E**) Cryo-EM structure of Ara h 6 bound to Fabs 79 and 168 with the highlighted region displaying interactions at the interface between the Fabs. (**F**) Fab 79’s dissociation from Ara h 6 decreases when Fab 168 is bound first (pink), compared to when Fab 166 is bound first (turquoise) or when it binds alone (orange) (top). Fab 79’s k_dis_ decrease when Fab 168 is bound first is significant (p<0.01 (**)) (bottom). One-way ANOVA with a Dunnett’s post hoc test was used here to test values against PBS (n = 5 to 9; p<0.05 (*); p<0.0001 (****)).

The generalizability of this cooperative binding mechanism for IgE potency in mast cell priming was further supported by an Ara h 6-binding IgE mAb pair, 79 and 168, that showed unusually high LAD2 degranulation (33%) upon Ara h 6 stimulation (Fig. 6D). We identified inter-Fab contacts between these antibodies in their co-complex structure with Ara h 6 (Fig. 6E). Fab 79 showed enhanced binding to Ara h 6 when the allergen was pre-bound by Fab 168 (K_d_ = 8.3 nM), but not Fab 166 (K_d_ = 41 nM) (Fig. 6F), for which no inter-Fab contacts were identified structurally. While this change in K_d_ is more modest than for Fab 124 with Fab 74 or Fab 84 (Fig. 6B), LAD2 degranulation with Ara h 6 stimulation is significantly higher for the 79-168 IgE pair, compared to the 79-166 pair (Fig. 6D), despite the similar inter-Fab angles of these pairs (88° and 95°, respectively).

### Fab glycosylation is prevalent and can alter allergen specificity

N-glycosylation of asparagine residues at N-X-S/T glycosylation sequons within human antibody variable domains (Fab glycosylation) is a frequent modification for serum IgG antibodies (*30–32*), including IgG4, but it is unknown whether such Fab glycosylation has any role in allergic diseases. We identified potential Fab glycosylation motifs in 22 of the 54 mAbs in our panel, excluding seven additional sequences that had proline within the motif (N-P-S/T), decreasing the likelihood of glycosylation. Consistent glycan density was resolved in all cryo-EM maps of Fabs containing a N-glycosylation motif (Figs. 2 and 3) except for Fab 79, whose N-N-T motif however was successfully glycosylated in Fab 153 (fig. S8A). These five glycosylated Fab cryo-EM structures target four distinct Ara h 2 or Ara h 6 epitope bins.

We mapped the N-glycosylation motifs to the FR3 region, corresponding to the DE loop situated between CDR2 and CDR3 (fig. S8A). The two Bin 4 antibodies, mAb 95 (fig. S8A) and mAb 90 (not shown), have IGHV1-8 germline-encoded N-glycosylation sites (N73 on mAb 95), while mAbs 124 (N77), 153 (N76), and 69 (N71) acquired N-X-S/T motifs by SHM (fig. S8A, green to red change). mAb 69 was unique in having glycosylation of its kappa chain instead of HC glycosylation. mAbs 95, 90, and 124 bind Ara h 2; mAb 153 binds Ara h 6; and mAb 69 binds both Ara h 2 and Ara h 6.

To test whether Fab N-glycosylation affects Ara h 2 or Ara h 6 binding or IgE functional activity, we mutated the N-X-S/T motifs to D-X-S/T to prevent N-linked glycosylation of the asparagine amide group. Mutation of the GL-encoded N-glycosylation site in the natively Ara h 2-specific mAb 95 (mAb 95 N73D), resulted in the gain of detectable binding to Ara h 6 (K_d_ = 168 nM) in addition to Ara h 2 (fig. S8B). N-glycosylation motif mutation in the other Fabs did not lead to novel binding specificity, but modulated binding affinity (fig. S8B, right). N-glycosylation site mutation of mAb 69’s kappa chain (N71D) resulted in greatly diminished binding of IgG, IgE, and Fab to Ara h 2 (fig. S8C) or Ara h 6 (data not shown), potentially due to destabilization of the antibody (*31*). These data indicate that Fab N-glycosylation sites, either in the germline sequences, or in mutated members of allergen-binding clones, can modulate the specificity, affinity, and stability of peanut allergen-specific antibodies.

### Exceptional IgE epitope competition by mAb 153

Our structural studies revealed new structural antibody classes exemplified by mAbs 153 and 124, targeting epitopes that overlap multiple other major epitope bins (Figs. 4J and 4D). These antibodies have the potential for broad Ara h 6/Ara h 2 neutralization if they can efficiently block allergen engagement of mAbs targeting the neighboring dominant bins. To functionally test this blocking potential, we examined mAb 153 IgG’s ability to inhibit LAD2 mast cell degranulation induced by IgE mAbs targeting epitopes that overlap (mAbs 79, 83, and 166) or do not overlap (mAbs 167 and 168) its epitope. After pairs of purified IgEs were incubated with LAD2 human mast cells, purified natural Ara h 6 or a pre-formed complex of mAb-153(IgG)-Ara h 6 was added to stimulate degranulation, and beta-hexosaminidase release was measured (fig. S8D). The presence of mAb 153 IgG did not affect Ara h 6 stimulation for IgE mAb pair 167 and 168, but it did partially block Ara h 6-triggered degranulation by two other IgE pairs (fig. S8D, right), for which mAb 153’s epitope overlaps the epitopes of one or both of the added IgEs.

## Discussion

Factors that determine the severity of food allergy reactions and the extent of degranulation of masts cells upon allergen exposure are not fully understood. Here, we have taken a reductionist approach by studying the antibodies expressed by allergen-specific B cells from IgE-expressing clones of peanut allergic patients. Prior X-ray crystallographic structures of Ara h 2- and Ara h 6-reactive IgGs and IgEs have identified conformational epitopes on these allergens and highlighted examples of structural convergence (*16–18*). To build upon this work, we markedly increased the scale of structural characterization of Ara h 2- or Ara h 6-bound antibodies by developing cryo-EM methods suitable for these very small allergen proteins. Our data define the epitope landscapes of these allergens, identify structural determinants of allergen recognition, and clarify how IgE binding geometry and epitope combinations influence the strength of mast cell degranulation.

Determining cryo-EM structures of peanut allergens, Ara h 2 and Ara h 6, in complex with antibodies (Figs. 2 & 3) was challenging due to the small size of these allergens (less than 20 kDa). Optimized cryo-EM conditions and strategic combinations of Fab mixtures enabled efficient structural determination of nine Ara h 2-reactive and eight Ara h 6-reactive antibodies. This revealed eight previously uncharacterized epitopes in addition to antibodies targeting known bins, demonstrating that most of the Ara h 2 and Ara h 6 surfaces are accessible to antibody recognition. Competition-based epitope binning of mAbs closely correlated with structural epitope clustering; germline gene segment usage was also correlated with epitope specificities. Our structures further showed that GL-encoded paratope features provide a foundation for allergen recognition, with shared SHM across antibody families strengthening their affinities for the allergen. For the newly classified Ara h 2 bin, Bin 4, fifteen V_H_1-8/V_K_4-1 encoded mAbs represented a common public clonotype, revealing strong genetic and structural convergence (Figs. 4A-4B & fig. S6A).

Our data identify several Ara h 2-specific epitopes and distinct antibody classes targeting established sites through alternative binding modes, all showing elements of sequence and structural convergence. Notably, the newly identified epitopes targeted by mAbs 153 (Bin 5) (Figs. 4I & 4J) and 124 (Bin 5) (Figs. 4C & 4D) were positioned at the intersection of other major epitopes, suggesting potential for neutralizing IgGs (fig. S8D). For Ara h 6, we identified four previously uncharacterized conformational epitopes targeted by Ara h 6-specific antibodies (Figs. 4G-4I). Comparison of Ara h 2 and Ara h 6 epitopes revealed analogous sites across both allergens, indicating shared patterns of antibody elicitation and recognition of these 2S albumin allergens.

The key features of human IgE antibodies that sensitize mast cells for activation in response to a natural allergen are critical for understanding the pathogenesis of disease, but have been unclear. Our data indicate that lower inter-Fab angles and distances (Fig. 5), along with inter-Fab cooperativity (Fig. 6), can increase human IgE mixture potency for LAD2 human mast cell degranulation with natural Ara h 2 allergen. These results may help explain why IgE concentrations alone do not accurately predict peanut allergy severity, as the specific IgEs found within a person may synergistically act to produce a more robust mast cell degranulation response because of optimal inter-Fab angles, distances, or cooperative interactions. Many potent allergens, including 2S albumins, have been noted to be small molecules with low molecular weight (*5, 33, 34*). Close spacing of epitopes on small allergens might facilitate inter-Fab cooperativity and enhanced degranulation. In addition to influencing the strength of degranulation, cooperative interactions could potentially shape B cell selection and clonal expansion, if low affinity BCRs, such as those with the sequence of mAb 124, can bind allergen more tightly in the presence of antibodies derived from other abundant public clones like mAb 74. Intramolecular epitope spreading, whereby B-cell epitope diversity for a target protein or proteins increases over time, has been reported for allergen peptide array data and is correlated with allergy severity (*7, 8*). Inter-Fab cooperativity may be a simple mechanism promoting such intramolecular epitope spreading.

Another notable feature highlighted by our structural analyses is the presence of Fab glycosylation in five mAbs (fig. S8A). Antibody Fab glycosylation is an understudied post-translational modification despite its presence in 10-14% of serum IgGs in healthy individuals and up to 86% of antigen-specific IgGs in certain autoimmune diseases, such as rheumatoid arthritis (*35, 36*). In our data, N-glycosylation motifs were predominantly introduced through SHM, with the exception of V_H_1-8/V_K_ 4-1-encoded Bin 4 mAbs, in which the motif is GL-encoded (fig. S8A). This is consistent with the prior observation that N-linked glycans are frequently acquired by SHM at GL-predisposed sites within the CDRs or the DE loop (*31*). All Fab glycans observed in our cryo-EM structures localized specifically to the DE region of either the HC (four mAbs) or the kappa LC (one mAb). Though these glycans are not part of the paratope, mutational knockout of glycosylation site asparagines caused changes in binding affinity and reactivity to Ara h 2 or Ara h 6 in three of the four mAbs tested (figs. S8B & S8C). While DE loops are not typically considered key players in antigen engagement, mutations in this region have been associated with altered antibody specificity and affinity, potentially due to their proximity to the antigen. Our results indicate that antibody Fab glycosylation may play a role in allergic responses by modulating allergen recognition.

The results from this study also may help in assessing responses to oral immunotherapy for peanut allergy. For example, the extensive mapping of epitopes on Ara h 2 and Ara h 6 here highlights epitopes that could maximally block allergen binding to multiple IgE epitopes simultaneously, as mAb 153 does on Ara h 6 (fig. S8D).

Limitations of this study include the fact that although the allergen-specific antibodies we studied were from B cell clones containing IgE-expressing B cells, the allergen-binding B cell sorting strategy we used did not directly isolate the IgE-expressing cells, likely due to low surface BCR expression (*12*) and their rarity in the peripheral blood (*13–15*). The mast cell degranulation data were derived from the LAD2 human mast cell line to enable use of a standardized cell type, but the sensitivity of this cell line in culture, as with other *in vitro* assays, may differ from mast cells *in vivo* in the tissues of the human body. Other factors beyond IgE quality and concentration, such as mast cell-intrinsic characteristics, may also influence the sensitivity of mast cells for degranulation upon allergen exposure. This study also focused on pairs of pure IgE molecules for functional studies on mast cells, whereas *in vivo* a patient’s mast cells likely bind many more IgE species simultaneously, which could potentially dilute or otherwise influence the potency of IgEs capable of causing allergen-dependent degranulation.

Greater fundamental understanding of B-cell functional alterations underlying peanut allergy, and correlated with successful OIT, could lead to improvements for desensitization or tolerization protocols by providing earlier feedback about a patient’s response to a new regimen. Using our expanded set of Ara h 2 and Ara h 6 epitope bins and new insights into factors that promote degranulation, therapeutic antibodies targeting these epitopes could be developed as a novel and specific immunotherapy approach. Monitoring IgE quality, and not just quantity, with peanut allergic patient serological assays could help improve predictive value of the likelihood of a patient having a severe reaction to peanut ingestion during OIT. Serological assays to measure plasma antibody binding or degranulation after blocking with our panel of antibodies could provide a way forward, either alone or in combination with other laboratory assays.

## Acknowledgments

We thank the participants who joined the POISED allergy clinical trial and their families; Terence Hui and Christina Lopez (Sartorius Corporation (Fremont, CA)) for their expert assistance in biolayer interferometry; Diane Dunham and Jackson Schuetz (Stanford University) for their help in assessing cell quality; and Hannah L. Turner and Charles A. Bowman (The Scripps Research Institute) for their help with electron microscopy, data acquisition, and data processing.

## Funding

NIH/NIAID U19 AI104209 (SJG, KCN, RSC, SDB) NIH R01 AI165373 (SJG)

NIH R01 AI125567 (SDB)

NIH 75N93024C00075 (SDB, SBS, RSC, SJG, ABW, SB) NIH/NIAID U01 AI182039 (SBS, RSC, SJG)

NIH/NIAID U01 AI140498 (KCN)

U.S. Department of Defense HT9425-23-1-1048 (SJG)

SBS receives additional research support from Regeneron, DBV Technologies, Aimmune, ALK Therapeutics, Novartis, RAPT Therapeutics, Consortium of Food Allergy Research (CoFAR), and Food Allergy Research and Education (FARE).

RSC has additional funding from CoFAR and FARE.

NIVI Research Center is part of The Novo Nordisk Foundation Initiative on Vaccines and Immunity (NIVI) and is supported by The Novo Nordisk Foundation (Grant number: NNF23SA0088562).

SDB received philanthropic support from an anonymous donor.

KCN and RSC received philanthropic gifts from the Sunshine Foundation, Friend Family Foundation, Crown Family Foundation, Naddisy Family Foundation, Koch Family Foundation, Kepner Family, Mondre Family, and Levin Family Foundation.

## Author contributions

Conceptualization: SDB, SAJ, SB, RAH, MFQ Methodology: SDB, SAJ, RAH, SB, MFQ, EH, AS

Software: SAJ, RAH, LCL

Validation: SAJ, SB, SDB, ABW, EH, MFQ, RAH, SJG, PvT, JF, AS

Formal analysis: SAJ, SB, MFQ, EH, RAH, AS, JRL

Investigation: SAJ, SB, RAH, EH, MFQ, JYL, JRL, AS, ZF, GG, LCL

Visualization: SAJ, SB, SDB

Resources: SAJ, SB, EH, SDB, SJG, PvT, JYL, RAH, MFQ, RSC, KCN, JF, MT, SYT, SBS, ABW

Data curation: SAJ, SB, EH, RAH, MFQ, LCL

Funding acquisition: SDB, SJG, KCN, RSC, ABW, SB, SBS

Project administration: SDB, SAJ, SB, SJG, EH, ABW, RSC, SBS, KCN Supervision: SDB, SJG, SB, SAJ, RSC, SBS, ABW, KCN, MT, SYT, RAH

Writing – original draft: SAJ, SB, SDB Writing – review & editing: All authors

## Competing interests

S.B.S. consults for Sanofi, Genentech, and DBV Technologies. R.S.C. is an advisor for Novartis, Intrommune Therapeutics, Phylaxis, Genentech, Latitude, RAPT, Blueprints Therapeutics, and Grow Happy; and owns stock for Intrommune Therapeutics and Grow Happy. S.J.G. is a Scientific Advisor for Evommune, Inc.; is on the Scientific Advisory Board for Jasper Therapeutics, Inc.; and is on the Advisory Board for Enable Biosciences. S.D.B. consults for Regeneron, Sanofi, Novartis, Genentech, Pfizer, Visterra, and Otsuka; owns stock in AbCellera Biologics; and is a scientific cofounder of Immunera, Inc. A provisional patent application related to this work has been filed by Stanford University on behalf of S.D.B., S.B., R.A.H., S.A.J., and A.B.W.

## Data and materials availability

Cryo-EM maps and atomic models have been deposited at the Electron Microscopy Data Bank (EMDB) and the RCSB Protein Data Bank (PDB) with the following accession codes and PDB IDs: Ara h 2 with Fabs 68, 74, and 124 (EMD-77812, 36SC); Ara h 2 with Fabs 69, 72, and 90 (EMD-77814, 36SF); Ara h 2 with Fabs 166, 84, and 95 (EMD-77834, 36TF); Ara h 6 with Fabs 72 and 83 (EMD-77816, 36SH); Ara h 6 with Fabs 79, 166, and 168 (EMD-77818, 36SJ); Ara h 6 with Fabs 70, 167, and 153 (EMD-77827, 36SS); and Ara h 2 with Fabs 22S1, 133, and 68 (EMD-77829). An MTA agreement with Applied Biological Materials Inc. (Richmond, Canada) prevents us from sending LAD2 cells to other researchers.

**Supplementary Materials**

Materials and Methods

Figs. S1 to S8

Tables S1 to S3

References (*37–59*)

