## Supplementary_information for "Peanut-specific IgE epitopes and cooperativity drive mast cell degranulation potency"

Corresponding authors: sboyd1@stanford.edu; sandhya@scripps.edu


**The PDF file includes:**

Materials and Methods
Figs. S1 to S8
Tables S1 to S3
References (*37–59*)

### Materials and Methods

**POISED participant description:** The phase 2 POISED clinical trial (ClinicalTrials.gov, NCT02103270) had a total of 120 participants, aged 7–55 years old with 81 males and 39 females (*19*). Participants were randomized into either peanut oral immunotherapy (OIT) (95 participants) or placebo OIT (25 participants) groups for 104 weeks. After the desensitization double-blind, placebo-controlled food challenge (DBPCFC) at week 104, peanut OIT participants transitioned to either peanut avoidance (peanut-0) or continued consuming 300 mg peanut per day (peanut-300) for 52 weeks, with blood samples and DBPCFCs conducted every 3 months during that time.

#### Flow sorting to isolate Ara h 2-binding mAbs:

***Allergen tetramer preparation:*** Natural Ara h 2 (nAra h 2) allergen tetramers were generated by stepwise addition of APC streptavidin (BioLegend, Cat#405207) and BV711 streptavidin (BioLegend, Cat#405241) to biotinylated natural purified Ara h 2 (Millipore Sigma, Cat#BI-NAH2-1) at a 4:1 molar ratio (biotinylated Ara h 2:streptavidin). Streptavidin-fluorochrome conjugates were added in 5-10 equal aliquots every 20 minutes on ice. Following the final addition, free biotin (4 µM final concentration) was added to quench any remaining unoccupied streptavidin sites. Tetramers were stored at 4°C protected from light and used within three days. Tetramers were used at a concentration of $5 \times 10^{-12}$ moles of antigen per one million cells.

***B cell isolation and cell sorting:*** Peripheral blood mononuclear cells (PBMCs) were isolated using SepMate-15 PBMC isolation tubes (STEMCELL Technologies, Cat#85415) and cryopreserved in 90% heat-inactivated FBS (Gibco, Cat#A5670801) and 10% DMSO (Sigma-Aldrich, Cat#472301) for long-term storage in liquid nitrogen. Cells were incubated with TruStain FcX (BioLegend, Cat#422302) for 15 minutes and stained on ice in the dark for 1 hour with antibodies against APC/Cy7-CD3 (BioLegend, Cat#300318), APC/Cy7-CD14 (BioLegend, Cat#367108), APC/Cy7-CD16 (BioLegend, Cat#302018), APC/Cy7-CD235a (BioLegend, Cat#349116), PE/Cy7-CD19 (BioLegend, Cat#302216), PE/Dazzle594-IgD (BioLegend, Cat#348240), AlexaFluor700-CD38 (BioLegend, Cat#356624), and BV605-CD27 (BioLegend, Cat#302830); live/dead aqua cell stain (Invitrogen, Cat#L34957); and APC-Streptavidin-nAra h 2 and BV711-Streptavidin-nAra h 2 tetramers. Single CD19+/CD3-/CD14-/CD16-/CD235a-/IgD- B cells that exhibited dual positivity for APC and BV711 were sorted into 96-well plates containing 10 µL ice-cold catch buffer (10 mM Tris pH 8.0 (Sigma-Aldrich, Cat#648314); 10 U RNaseOUT (Invitrogen, Cat#10777019)). 96-well plates were stored overnight at -80°C before RT-PCR. FACS was performed on a FACSAria II or FACSAria Fusion flow cytometer (BD Biosciences). Flow cytometry data were analyzed using FlowJo software (Waters Biosciences).

***Single cell immunoglobulin sequencing:*** cDNA libraries were generated from sorted cells in 96-well plates using Superscript III reverse transcriptase (Invitrogen, Cat#18080093) following the manufacturer’s guidelines. Reverse transcription for cDNA generation was primed using random hexamer primers (Promega, Cat#C1181). Following reverse transcription, single-cell amplification of IGHV, IGKV, and IGLV chain genes was carried out as previously described (*20*). RT-PCR products were visualized on a 1.5% agarose gel (Invitrogen, Cat#16500500) to identify successfully amplified products, which were then sent for Sanger sequencing.

***Single cell gene sequence analysis:*** Forward and reverse sequence reads were merged and manually inspected using Geneious Prime software, version 2022.0.1 (Geneious). Immunoglobulin gene calling and annotation for assembled nucleotide reads was performed using IgBlast, version 2.2.29+, originally described in 2013 (*37*). Single cells with productive immunoglobulin rearrangements for heavy and light chains were formatted for expression, with uncalled residues at 5’ and 3’ ends completed using germline IGHV and IGHJ gene sequences to produce a full-length product.

**Monoclonal antibody production in CHO cells:** Expression plasmids containing IGHV, IGKV, or IGLV sequences of interest were synthesized and plasmids were transformed into *E. coli* to produce glycerol stocks (Twist Bioscience). Sufficient amounts of expression plasmids for transfection were purified using the QIAprep Spin Miniprep Kit (Qiagen, Cat#27106) or Plasmid Plus Maxi Kit (Qiagen, Cat#12963). Pairs of heavy chain (IgG1 or IgE) and light chain (kappa or lambda) expression plasmids were transfected into ExpiCHO-S™ cells using the Max Titer protocol in the ExpiCHO Expression System Kit (Gibco, Cat# A29133). Cultures at $6 \times 10^6$ cells/mL were transfected with one microgram of total plasmid DNA per mL cells and incubated with shaking at 37°C, 8% $CO_2$, and 80% relative humidity for 18-22 hours. After the incubation, the cultures were grown at 32°C and 5% $CO_2$ after ExpiFectamine CHO Enhancer and ExpiCHO Feed were added. ExpiCHO Feed was added again on day 5. On day 14, the cell supernatants containing the monoclonal IgG1 or IgE were harvested.

**IgG1 purification:** Collected cell supernatants were filtered through 0.80 micron syringe filters (Corning, Cat#431221) and then diluted with 2x binding buffer (50 mM Tris-HCl, 50 mM NaCl, pH 7.1 or 7.4). An AKTA Start affinity chromatography system with a 1 mL HiTrap Protein A HP column (Cytiva, Cat#29048576) was used to purify the IgG1s. Diluted supernatants were applied to the column; washed with five column volumes of 1x binding buffer; eluted with 3 column volumes of 0.1 M citric acid, 0.1 M NaCl in 1 mL fractions; and neutralized with 1/10 volume 1 M Tris-HCl, pH 8.0 (Thermo Scientific Chemicals, Cat#J22638.AP). Peak fraction eluates containing purified IgGs were dialyzed into PBS (Millipore Sigma, Cat#6507) using Slide-A-Lyzer MINI Dialysis Devices, 10K MWCO (Thermo Scientific, Cat#88404) and IgG1 concentrations were quantitated using a Thermo Scientific NanoDrop One spectrophotometer (Protein IgG setting). If needed, IgG1s were concentrated using Amicon Ultra Centrifugal Filters, 10 kDa MWCO (Millipore, Cat#UFC501096).

**Fab generation and purification:** Fabs were generated from isolated monoclonal IgG1 antibodies using the Pierce Fab Micro Preparation Kit (Thermo Scientific, Cat#44685). After overnight digestion with immobilized papain in an end-over-end mixer at 37°C per the manufacturer’s instructions, Fabs were purified using CaptureSelect IgG-Fc magnetic agarose beads (Thermo Scientific, Cat#2882852005). Samples with added beads were rotated end-over-end for 30 minutes at room temperature to bind Fc fragments. Supernatants containing Fabs were then collected after the tubes were put on a magnet. Purified Fab samples were next concentrated with 10 kDa MWCO Amicon Ultra Centrifugal Filters (Milipore, Cat#UFC501096), reconstituted in PBS (Millipore Sigma, Cat#6507), and concentrated a second time to remove residual cysteine in the Fab digestion buffer. Fab concentrations were determined using a Thermo Scientific NanoDrop One spectrophotometer (Protein IgG setting).

**BLI assays:** A Sartorius Octet RED96 biolayer interferometer was used. For epitope binning experiments, biotinylated purified natural Ara h 2 (Millipore Sigma, Cat#BI-NAH2-1) or Ara h 6 (Millipore Sigma, Cat#BI-NAH6-1) were loaded at 50 nM onto Octet streptavidin (SA) biosensors (Sartorius, Cat#18-5020). Octet kinetics buffer (Sartorius, Cat#18-1105) was used for all protein dilutions, and 10 mM glycine-HCl, pH 1.5 (Cytiva, Cat#BR100354) was used to regenerate biosensor tips for reuse. Purified IgG1s (200 nM) were first screened for binding to Ara h 2- or Ara h 6-loaded tips and a subset of mAbs that bound best were picked as saturating Ab1s. For epitope binning, 50 nM saturating IgG1 mAbs were bound to biosensors for 10 minutes before 25 nM competing Ab2 IgG1 mAbs were bound for 5 minutes. Fractional signals were calculated relative to the maximal possible signal obtained if buffer, not saturating Ab1, was presented before Ab2, and these values were used to determine if inhibited or normal binding was present.

For cooperativity testing, 150 nM Fabs were used and an extra dissociation step was added at the end, compared to the epitope binning experiments, which allowed the Ab2 $k_{dis}$ to be determined. Longer 800 second binding and dissociation steps were used in the cooperativity experiments to increase the experimental sensitivity.

For $K_d$ determination, including $k_{on}$ and $k_{dis}$ quantitation, Fabs at different concentrations (typically 150 nM to 800 nM) were tested for binding to Ara h 2- or Ara h 6-loaded tips. Association and dissociation steps were usually 800 seconds, though this was lengthened to up to 1800 seconds for weaker binders. In a few cases, bivalent mAbs needed to be tested because of Fab instability or too weak Fab binding. Data were analyzed using Octet Studio Analysis software, version 13.0.3.52 (Sartorius). For Fabs, a 1:1 binding model was used for data fitting, while a 1:2 bivalent analyte model was used to fit IgG1 or IgE binding data.

**Antibody $V_H$-phylogenetic tree:** The phylogenetic tree based on mAb $V_H$ gene usage was constructed with heavy chain nucleotide sequences using the Clustal Omega multiple sequence alignment tool.

**IgE purification:** Collected CHO cell supernatants were filtered through 0.80 micron syringe filters (Corning, Cat#431221). Capto L resin (Cytiva, Cat#17547801) or CaptureSelect IgE affinity matrix (Thermo Scientific, Cat#2943542005) were equilibrated in BupH phosphate buffered saline (Thermo Scientific, Cat#28372). PBS-equilibrated Capto L resin (IgK-containing IgE) or CaptureSelect IgE affinity matrix (IgL-containing IgE) were added to the supernatants and they were rotated end-over-end for one hour at room temperature. Sample mixtures were then passed through an empty PD-10 disposable column (Cytiva, Cat#17043501) to collect the resin. The resin was washed with 10 column volumes of BupH phosphate buffered saline (Thermo Scientific, Cat#28372), and IgE was eluted with 10 column volumes Pierce IgG elution buffer (Thermo Scientific, Cat#21004), and neutralized with 1/10 volume 1 M Tris-HCl, pH 8.0 (Thermo Scientific Chemicals, Cat#J22638.AP). Purified IgEs were next dialyzed into PBS (Millipore Sigma, Cat#6507) using Slide-A-Lyzer MINI Dialysis Devices, 10K MWCO (Thermo Scientific, Cat#88404). To remove unpaired light chains, samples were concentrated with Pierce 50K MWCO concentrators (Thermo Scientific, Cat#88504), reconstituted with PBS, and concentrated a second time. IgE concentrations were determined using a Thermo Scientific NanoDrop One spectrophotometer (Protein IgG setting).

**LAD2 human mast cell culture:** The Laboratory of Allergic Diseases 2 human mast cell line (*38*) (LAD2 human mast cells) were obtained from Applied Biological Materials (ABM, Cat#T8157). LAD2 mast cells were cultured in Iscove Modified Dulbecco Medium (IMDM) (Gibco, Cat#12440053) supplemented with 1% penicillin/streptomycin (Gibco, Cat#15140122), 1% sodium pyruvate (Gibco, Cat#11360070), 1% Minimum Essential Medium (MEM) vitamin solution (Gibco, Cat#11120037), 1% MEM non-essential amino acids (Gibco, Cat#11130-036), 1% commercial solution of Insulin-Transferrin-Selenium (ITS-G) (Gibco, Cat#41400045) and 0.3% deionized bovine serum albumin (BSA) (Sigma-Aldrich, Cat#A9647). Additionally, 3% of pre-harvested supernatant of Chinese Hamster Ovary (CHO)-cells secreting mouse stem cell factor (SCF, corresponding to 50 ng/mL, a suitable substitute for human SCF for human mast cell cultures (*39*)) was freshly added to the culture medium after each cell culture. LAD2 mast cells were maintained in a T75 culture flask (NEST® Cat#708003) at 0.5-1 x $10^6$ cells/mL in 10 mL at 37°C and 5% $CO_2$. The cells were cultured twice weekly, with a complete replacement of the culture medium once a week and a hemi-depletion performed four days later. The cells in culture medium were subjected to slow centrifugation (200 x *g* for 6 minutes at room temperature), followed by careful removal of the culture medium supernatant and resuspension of the cell pellet in fresh SCF-supplemented medium. Prior to functional analyses, LAD2 mast cells were rested for at least 24 hours after SCF supplementation.

**LAD2 human mast cell degranulation assays:** 42 µL LAD2 human mast cells ($10^6$ cells/mL) were added to wells in a 96-well v-bottom cell culture microplates (Greiner Bio-One, Cat#651180). One purified IgE mixture (400 ng total IgE/well) was added to each well and the plate was incubated in a humidified stationary incubator at 37°C, 8% $CO_2$, for 16-17 hours. This standard incubator was used for all subsequent incubations. The next day, the cells were harvested with a 450 x *g*, 5 minute, room temperature spin in an Eppendorf 5810 R centrifuge. The cells were then washed twice with 100 µL Tyrode’s salts buffer (Sigma-Aldrich, Cat#T2397), resuspended in 90 µL Tyrode’s salts buffer, and incubated for 15 minutes in the standard incubator. LAD2 degranulation was then induced by incubating the cells for one hour at 37°C, 8% $CO_2$, after adding to each well 10 µL of 10x stimulants: 50 ng/µL anti-human IgE antibody (positive control) (Bethyl, Cat# A80-109A); Tyrode’s salts buffer (negative control); and 1 ng/µL purified natural Ara h 2 (InBio, Cat#NA-AH2-1) or Ara h 6 (InBio, Cat#NA-AH6-1). Then, the cells were harvested with a 450 x *g*, 5 minute, 4°C spin in an Eppendorf 5810 R centrifuge. The plates were next tilted at 45° and 50 µL supernatant was removed and transferred to a Nunc 96-well flat-bottom black microplate (Thermo Scientific, Cat#137101) (supernatant plate). To produce the cell lysate sample, 6.25 µL 10% Triton X-100 (Thermo Scientific, Cat#85112) was added to each well with the cells; the cells were pipetted up and down 10 times; and 50 µL lysate was transferred to a black microplate (lysate plate). To quantitate the released beta-hexosaminidase with a fluorescent assay, 50 µL of 1.2 mM 4-Methylumbelliferyl-β-D-glucuronide hydrate (Sigma-Aldrich, Cat#69602) in 40 mM citric acid, 20 mM sodium phosphate dibasic, pH 4.5, was added to each well and the plates were incubated for one hour in the standard incubator. The reactions were quenched by adding 100 µL 400 mM glycine, pH 10.7, to each well. Fluorescent signal was quantitated at the top of each well with a Tecan Infinite M Plex plate reader with 351 nm excitation and 462 nm emission. To determine degranulation percentages, the signal from the supernatant was divided by the lysate signal, as detailed previously (*26*).

For the IgG1 blocking degranulation assays, an equimolar protein complex of [mAb 153 (IgG1)]:(Ara h 6) was formed with 20 minute incubation at room temperature and then was added as a stimulant to the LAD2 mast cells using the above protocol with no modifications.

**Fab generation for cryo-EM studies:** For cryo-EM purposes, Fab digestion was performed on mAbs recombinantly produced as IgG1s. Purified monoclonal IgG was digested with papain in freshly prepared digestion buffer [20 mM sodium phosphate, 10 mM EDTA, and 20 mM cysteine (pH 7.4)] at 37°C for 6 hours. The reaction was quenched with iodoacetamide, and the digested mixture was buffer exchanged into PBS using 30 kDa cutoff Amicon concentrators. The Fc fragments from the digested IgGs were removed using Capture select resin. The Fab fragments were further purified by size exclusion chromatography with a Superdex 200 increase 10/300 column (GE Healthcare) in TBS. Fab fractions were pooled and concentrated prior to complexing for cryo-EM studies.

**Cryo-EM and molecular modelling studies:**

***Cryo-EM sample preparation:*** Purified natural Ara h 2 (InBio, Cat# NA-AH2-1) or Ara h 6 (InBio, Cat# NA-AH6-1) at 1 µg/mL was incubated with Fab combinations at a 4x molar excess of each individual Fab. Complexes were incubated for 1 hour prior to purification by size-exclusion chromatography (SEC) using a Superdex 200 Increase column (GE Healthcare). SEC fractions containing the complexes were either deposited directly at low concentration (approximately 0.05 to 0.1 mg/mL) on graphene oxides on Quantifoil R 1.2/1.3 grids (EMS, Cat# GOQ400R1213) or concentrated to 0.25 to 0.7 mg/mL for deposition onto glow-discharged Quantifoil R 1.2/1.3 (EMS, Cat# Q3100CR1.3) or UltrAufoil 1.2/1.3 grids (EMS, Cat# Q350AR13A). Final concentrations for each complex were as follows: Ara h 6 with Fabs 79, 166, and 168 at 0.5 mg/mL; Ara h 6 with Fabs 167, 153, and 70 at 0.35 and 0.4 mg/mL; Ara h 2 with Fabs 22S1, 133, and 68 at 0.6 mg/mL; Ara h 2 with Fabs 84, 95, and 166 at 0.7 mg/mL; Ara h 6 with Fabs 72 and 83 at 0.25 mg/mL; Ara h 2 with Fabs 68, 74, and 124 at 0.38 mg/mL; and Ara h 2 with Fabs 69, 72, and 90 at 0.4 mg/mL. Grids were vitrified in liquid ethane using a Vitrobot Mark IV (Thermo Fisher Scientific). For Quantifoil and Au grids, vitrification was performed at 4°C, 100% humidity, 10s wait time, 3 to 3.5s blot times, and a blot force of 0. For graphene oxide grids, the conditions were 4°C, 100% humidity, 30s wait time, 2 to 2.5s blot times, and a blot force of 0. No detergents were used during grid preparation.

***Cryo-EM collection and processing:*** The movie frames were collected using EPU image acquisition software (Thermo Fisher Scientific) with a Falcon 4i detector (ThermoFisher Scientific) mounted on a ThermoFisher Scientific Glacios or Glacios 2, operating at 200 kV, at a nominal magnification of ×190,000. Data collection was performed at a total cumulative dose of 60 $e^-/Å^2$. CrypoSPARC Live motion correction was used for alignment and dose weighting of movies during data collection (*40*). Micrographs were curated based on their CTF estimations and subsequently used for particle picking (blob picker for initial picking and template picker and/or Topaz picker for final picking), particle extraction, iterative rounds of 2D classification, Ab-initio reconstructions, heterogenous refinements and final NU-refinements on CryoSPARC. Additional information can be found in table S2 and fig. S2.

***Cryo-EM model building:*** For model building, an initial model of Ara h 2-Fab complex was generated by docking the structure of Ara h 2 (PDB 8DB4) along with AlphaFold 3-predicted Fab models into the cryo-EM density using UCSF ChimeraX (*41, 42*). The refined Ara h 2 model from the initial build was used as the starting template for subsequent model building in combination with AlphaFold 3-generated Fab models. Iterative rounds of Rosetta relaxed refinement and manual Coot refinement were applied to generate the final models (*43, 44*). EMRinger and MolProbity metrics were evaluated following each round of Rosetta refinement or Phenix real-space refinement to identify the best refined models (*45, 46*). Phenix comprehensive validation was performed on the final models prior to PDB deposition. The final models and maps have been deposited in the PDB and Electron Microscopy Data Bank under accession codes listed in Table S2.

***Molecular Dynamics (MD) simulations to characterize antibody-allergen interfaces and quantify interactions:*** For our MD simulations, we used the available cryo-EM structures (this study) of 20 different Fabs in complex with Ara h 2 and Ara h 6 as starting structures. For mAb 83, we modelled the complex with Ara h 2, guided by the cryo-EM complex with Ara h 6. Additionally, we modelled the complex of Ara h 2 in complex with mAb 133, informed by the low resolution cryo-EM map. Similar to this, we also predicted the complexes of two additional antibodies of the $V_H$1-8 lineage (86 and 94). The starting structures for our simulations were prepared in MOE using the Protonate3D (*47*) tool (*Molecular Operating Environment (MOE), 2024.0601 Chemical Computing Group ULC, 910-1010 Sherbrooke St. W., Montreal, QC H3A 2R7, 2026*).

To neutralize the charges, the uniform background charge was applied, which is required to compute long-range electrostatic interactions (*48*). Using the tleap tool of the AmberTools25 package (*49*), the structures were soaked in cubic water boxes of TIP3P water molecules with a minimum wall distance of 12 Å to the protein (*50-52*). For all simulations, parameters of the AMBER force field 14SB were used (*53*).

We then performed 3 repetitions of 1 µs of classical molecular dynamics simulations for each complex, resulting in an aggregated simulation time of ~60 µs of simulation time. Molecular dynamics simulations were performed in an NpT ensemble using pmemd.cuda (*54*). Bonds involving hydrogen atoms were restrained by applying the SHAKE algorithm (*55*) allowing a time step of 2 fs. The Langevin thermostat was used to maintain the temperature during simulations at 300 K (*56, 57*) with a collision frequency of 2 $ps^{-1}$ and a Monte Carlo barostat (*58*) with one volume change attempt per 100 steps. The interaction energies were calculated with cpptraj using the interaction energy (LIE) tool (*59*). The electrostatic interaction energies were calculated for all frames of each simulation and provided the simulation-averages of these interactions. To calculate the interactions in the antibody-allergen interface for the cryo-EM and modelled complexes, we used the GetContacts tool (Stanford University, adate) (https://getcontacts.github.io/). The contacts and residues were numbered using the IMGT tool. For the CDR-L2 loop, we included 2 more residues as they form critical convergent interactions.

**Statistical analyses:** Statistical suites within Excel, version 16.101 (Microsoft) or Kaleidagraph, version 5.01 (Synergy Software) were used to calculate statistical significance values. One-way ANOVA tests with Tukey’s HSD or Dunnett’s post hoc tests, if needed, were used to determine if binding characteristics ($K_d$, $k_{on}$, and $k_{dis}$) or LAD2 human mast cell degranulation functional assay values were statistically significantly different from other values. A Tukey’s HSD test was used when one value was being compared with one other value, while a Dunnett’s test was used if more than one sample was being compared with a single control sample (e.g., PBS). Statistical test details, including how many independent replicates (n) were used to calculate means, standard errors, and statistical significance, are found in the figure legends and sometimes in the manuscript text. Significance was denoted as follows: $p<0.05$ (*); $p<0.01$ (**); $p<0.001$ (***); and $p<0.0001$ (****).

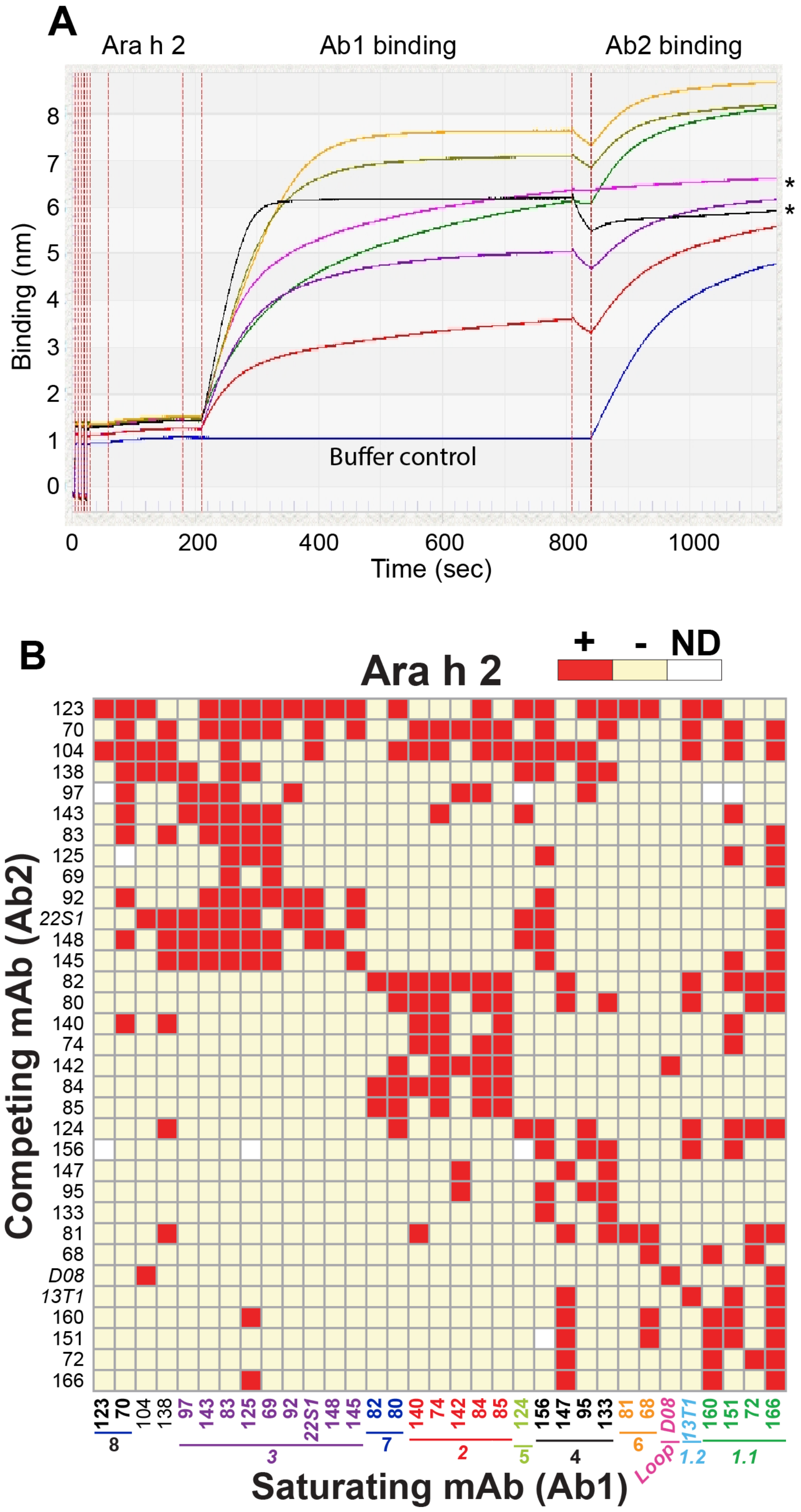

A
Ara h 2
Ab1 binding
Ab2 binding
Binding (nm)
8
7
6
5
4
3
2
1
0
*
*
Buffer control
0 200 400 600 800 1000
Time (sec)
B
Ara h 2
+ - ND
Competing mAb (Ab2)
123
70
104
138
97
143
83
125
69
92
22S1
148
145
82
80
140
74
142
84
85
124
156
147
95
133
81
68
D08
13T1
160
151
72
166
123 70 104 138 97 143 83 125 69 92 22S1 148 145 82 80 140 74 142 84 85 124 156 147 95 133 81 68 D08 13T1 160 151 72 166
8 3 7 2 5 4 6 Loop 1.2 1.1
Saturating mAb (Ab1)

**Fig. S1. BLI epitope binning experiments identify 10 Ara h 2 epitope bins.** (**A**) After biotinylated natural Ara h 2 is bound to streptavidin biosensor tips, a different saturating mAb (Ab1) is bound to each tip, except one tip is not coated (blue). Then, the competing mAb being tested (Ab2) is added. Maximal signal change is seen with the buffer control (blue), and strong inhibition is seen in two cases (*). Signal change relative to maximal signal is quantitated for each Ab1-Ab2 combination, helping to define epitope binning groups. (**B**) Shown is a hierarchically clustered (x axis) heatmap for epitope binning of 33 saturating mAbs that bound Ara h 2. Binding is in red (inhibited), yellow (normal), or white (not determined). 10 Ara h 2 epitope bins are shown here in different text and line colors (x axis), similar to the 10 bins found when more mAbs were tested (Fig. 1B). Three saturating mAbs in italics are from two previous studies (*16, 23*) and the epitope bin names from those studies are listed. “Loop” refers to the repetitive Ara h 2 DPYSPS motif bound by PA12P3D08 (*D08*) (*23*).

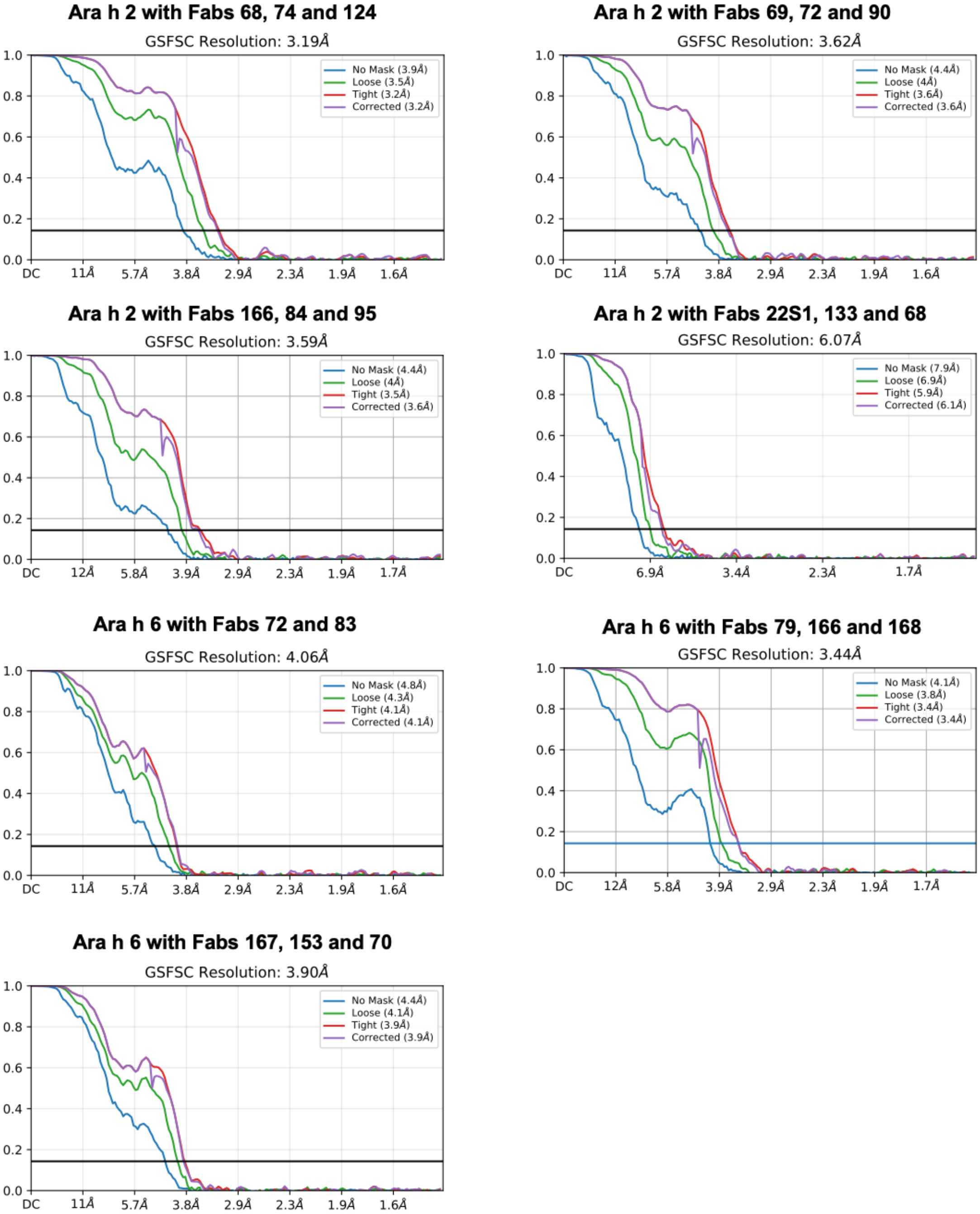


**Fig. S2. Cryo-EMPEM structure validation.** FSC curves for cryo-EMPEM reconstructions of Ara h 2 and Ara h 6 complexes with C1 symmetry imposed.

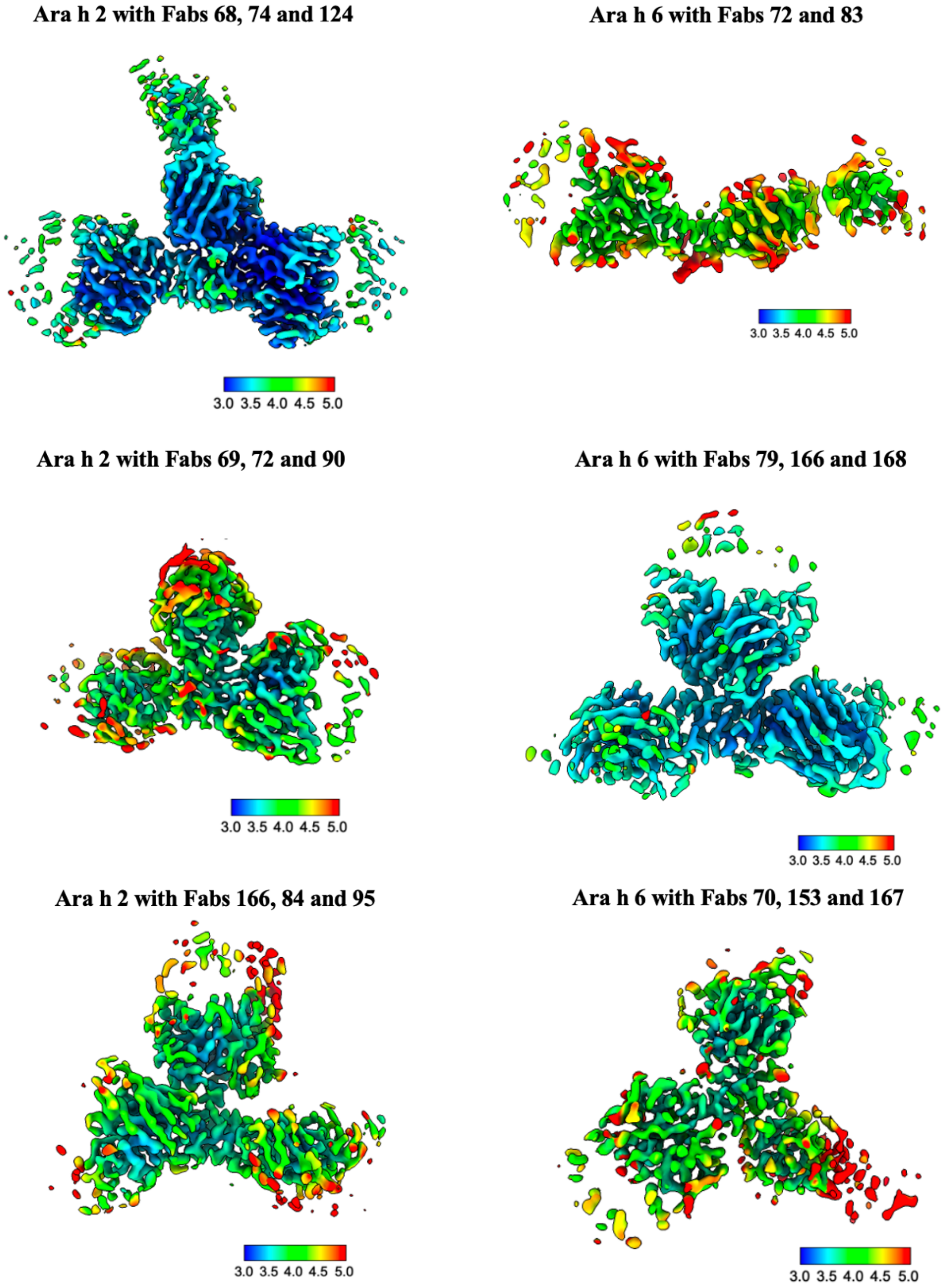


**Fig. S3. Local resolution maps for Ara h 2- and Ara h 6-Fab complexes.**

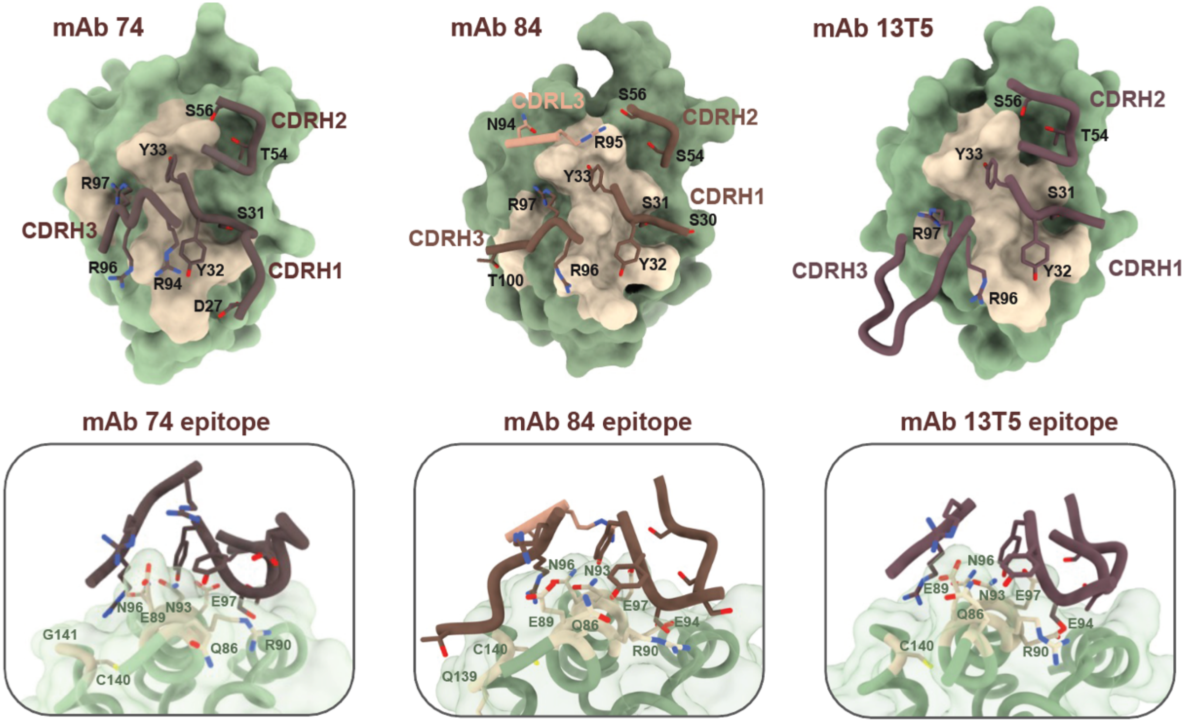


| | CDRH1 | CDRH2 | CDRH3 | CDRL1 | CDRL2 | CDRL3 | $V_H$ gene | $V_L$ gene | Affinity (nM) |
| --- | --- | --- | --- | --- | --- | --- | --- | --- | --- |
| mAb 74 | G**D**SIS**SYY** | IFT**T**G**S**T | A**R**D**RR**TVSGD-----WYFDI | QSISNR | RAS | QHYDSYSR---T | IGHV4-4, IGHD3-10, IGHJ2 | IGKV1-5, IGKJ1 | 10.7 |
| mAb 84 | GGSI**SSYY** | IFT**S**G**S**T | VRD**RR**TP**T**PVY-----WFLDL | QSINNH | GAS | QRSDN**NR**PVYT | IGHV4-4, IGHD2-21, IGHJ2 | IGKV1-39, IGKJ2 | 29.5 |
| mAb 13T5 | GGSMSSYY | IFTTGST | VRDRRGRSHDSNWYWYFDL | QTLSRN | GA- | QQSDNTPR--T | IGHV4-4 | IGKV1-39 | |

**Fig. S4. Ara h 2 engagement of bin 2 mAbs.** Epitope and paratope features of Bin 2 mAbs 74, 84 and 13T5. Antibody HC and LC CDRs engaging Ara h 2 are shown as licorice models with paratope side chains displayed and labeled (top). Ara h 2 is shown as a surface representation, with epitope residues highlighted in beige. The middle panel shows the corresponding epitope residues displayed and labeled. The lower panel shows the IMGT-assigned CDR amino acid sequences of mAbs 74, 84 and 13T5 (paratope residues shown in bold) along with inferred GL genes and affinities.

Structural analysis of Ara h 2 in complex with $V_H$4-4-encoded mAbs 74 and 84, belonging to a second major Ara h 2-specific epitope cluster previously exemplified by mAb 13T5 (*16*), reveals epitopes mainly comprised of residues 86-98 of Ara h 2 α3 with additional contacts at residues 139-141 in the C-terminal loop. Epitope recognition is primarily mediated by HC CDRs CDRH1-3, consistent with this bin’s LC usage variation. 13T5 has a longer CDRH3 (19 aa) compared with 74 (15 aa) and 84 (16 aa), indicating tolerance for variation in CDRH3 length. However, the major residue contacts, including a salt bridge mediated by R96 (Ara h 2 E8) and additional charged contacts by HC S31, S56, and R97, are conserved across these mAbs. Notably, the longer 11 aa CDRL3 of mAb 84 also enabled additional charged interactions mediated by N94 and R95 with Ara h 2 residues N96 and E97, respectively.

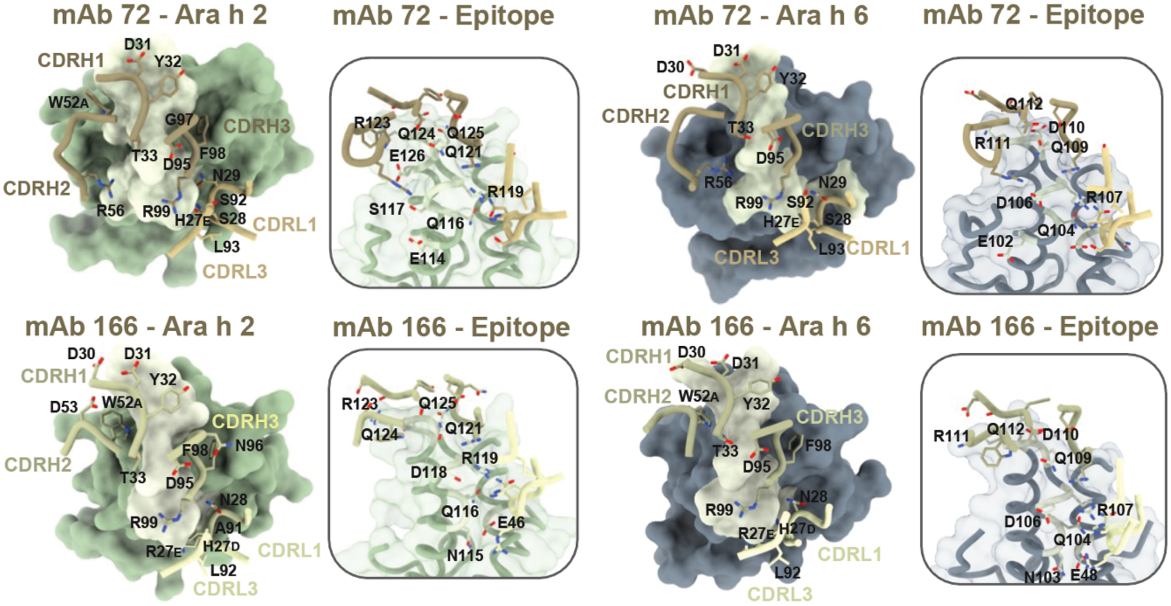


| | | ***CDRH1*** | ***CDRH2*** | ***CDRH3*** | ***CDRL1*** | ***CDRL2*** | ***CDRL3*** | ***Affinity (nM)*** |
|---|---|---|---|---|---|---|---|---|
| **mAb 166** | **Ara h 2** | GFTF**DD**Y**T** | IK**WD**GT IK | VK**DNGFR**SFDS | QSLE**HRN**GYYY | LGS | MQ**AL**ERWT | 5.5 |
| | **Ara h 6** | GFTF**DD**Y**T** | IK**W**DGT IK | VK**D**NG**FR**SFDS | QSLE**HRN**GYYY | LGS | MQA**L**ERWT | 8.6 |
| **mAb 72** | **Ara h 2** | GFTFD**DYT** | IT**W**DGG**R**T | VK**D**G**GFR**HFDY | QSLL**HSN**GYNY | LGS | MQ**SL**QTWT | 16.2 |
| | **Ara h 6** | GFTF**DDYT** | ITWDGG**R**T | VK**D**G**G**F**R**HFDY | QSLL**HSN**GYNY | LGS | MQ**SL**QTWT | 41.4 |

**Fig. S5. Epitope analysis of cross-reactive bin 1.1.** Epitope and paratope features of Bin 1.1 mAbs 72 and 166 with Ara h 2 (left) and Ara h 6 (right). Antibody HC and LC CDRs engaging allergens are shown as licorice models with paratope side chains displayed and labeled. Ara h 2 (green) and Ara h 6 (grey) are shown as surface representations, with epitope residues highlighted in light yellow. The outlined panels show the corresponding epitope residues displayed and labeled. The lower panel shows the IMGT-assigned CDR amino acid sequences of mAbs 72 and 166 along with their affinities to both allergens, which are similar. The paratope residues involved in interactions with Ara h 2 or Ara h 6 residues are shown in bold.

Structural analysis of these mAbs revealed convergence onto the recently defined epitope bin 1.1, previously targeted by mAb 23P34 (*16*). Antibodies to this epitope, including the published mAb 23P34, are encoded by the variable heavy-light gene pair, $V_H$3-43/$V_K$2-28, though our panel also included $V_H$3-9/$V_K$2-28- and $V_H$3-23/$V_K$1-5-encoded mAbs in this bin. These mAbs recognize an epitope formed by residues N115-E126 spanning the loop between helices 4 and 5, with additional stabilizing interactions on α2 of Ara h 2. The engagement is mediated by CDRH1-3, LCDR1, and LCDR3 residues with much of the paratope conserved across mAbs 72 and 166; HC residues D31 and R99 mediate key salt bridge interactions with R123 and D118 of Ara h 2. Additional mAb-specific salt bridge contacts were mediated by R56 of mAb 72 HC and R$27_E$ of mAb 166 LC. Notably, the arginine at position $27_E$ in mAb 166 LC, acquired through SHM from the GL serine (which is retained in mAb 72), enables mAb 166 to form an additional salt bridge with E46 of Ara h 2. Since structures of these mAbs were also resolved in complex with Ara h 6, we also defined the residues mediating cross-reactivity. These mAbs use similar paratopes to target an analogous epitope on Ara h 6 (residues E102-Q112), with D31 and R99 residues on the HC forming salt bridges with R111 and D106 on Ara h 6. As observed with Ara h 2, $R27_E$ of mAb 166 LC forms salt bridges with E48 on Ara h 6, while the serine at this position in mAb 72 forms a stabilizing hydrogen bond with E48. Together, these structural features define the molecular basis of for Bin 1.1 mAb cross-reactivity for Ara h 2 and Ara h 6.

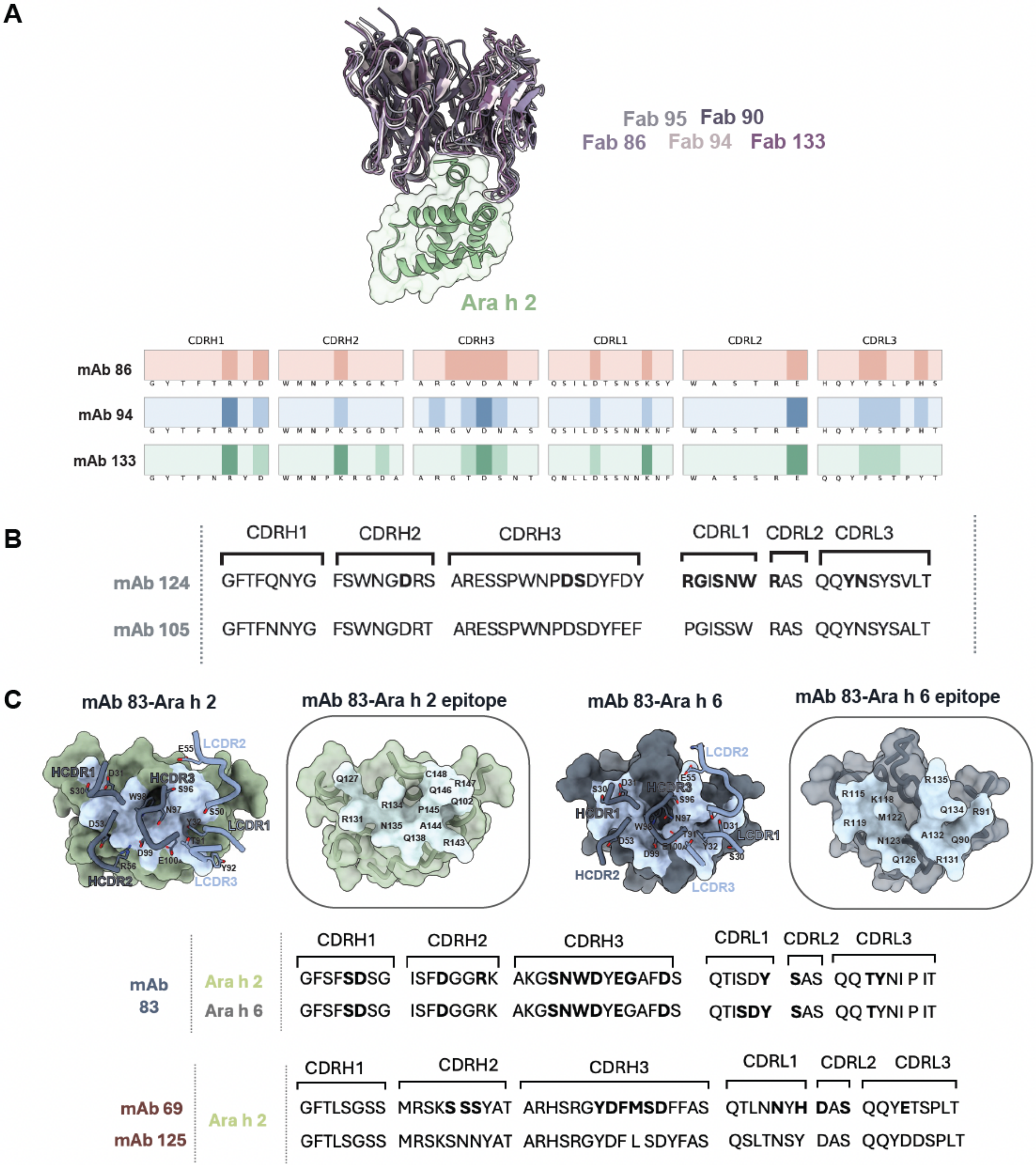


**Fig. S6. Epitope, paratope and sequence features of Ara h 2 and Ara h 6 mAbs.** (**A**) Structural overlay of Ara h 2-Bin 4 mAb complexes aligned on Ara h 2, shown as a ribbon model within a transparent surface (only one Ara h 2 model is shown for clarity). Structures include cryo-EM resolved complexes of Ara h 2 with mAbs 90 and 95 and MD-refined models of Ara h 2 with mAbs 86, 94, and 133. IMGT-assigned CDR sequences and paratopes for mAbs 86, 94 and 133 are shown below. The depth of color corresponding to each CDR residue depicts the strength of their interaction with residues on Ara h 2, the darker colors indicate strong interactions, as calculated from the Ara h 2-Fab models generated using MD simulations. (**B**) IMGT-assigned

CDR sequences of mAbs 124 and 105, with paratope residues of Fab 124 indicated in bold. (**C**) Paratope and epitope features of cross-reactive mAb 83 (Bin 3) recognizing Ara h 2 and Ara h 6. The antibody HC and LC CDRs contacting the allergens are depicted as licorice models, with interacting side chains shown and labeled. In the epitope panels, Ara h 2 (green) and Ara h 6 (steel gray) are shown as surface representations, with corresponding epitope residues highlighted and labeled. IMGT-assigned CDR amino acid sequences of mAbs 83, 69, and 125 are shown below, with paratope residues of Fabs 83 and 69 involved in allergen binding indicated in bold.

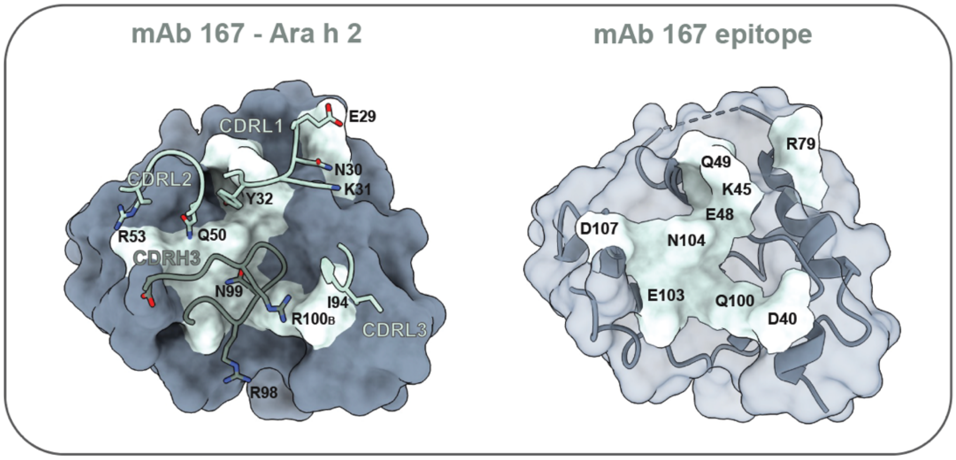


**Fig. S7. Epitope analysis of Ara h 6-specific mAb 167.** Paratope and epitope features of mAb 167 recognition of Ara h 6. Engaging HC and LC CDR residues are shown and labeled (left), and epitope residues are highlighted in light green on the surface representation of Ara h 6 (right).

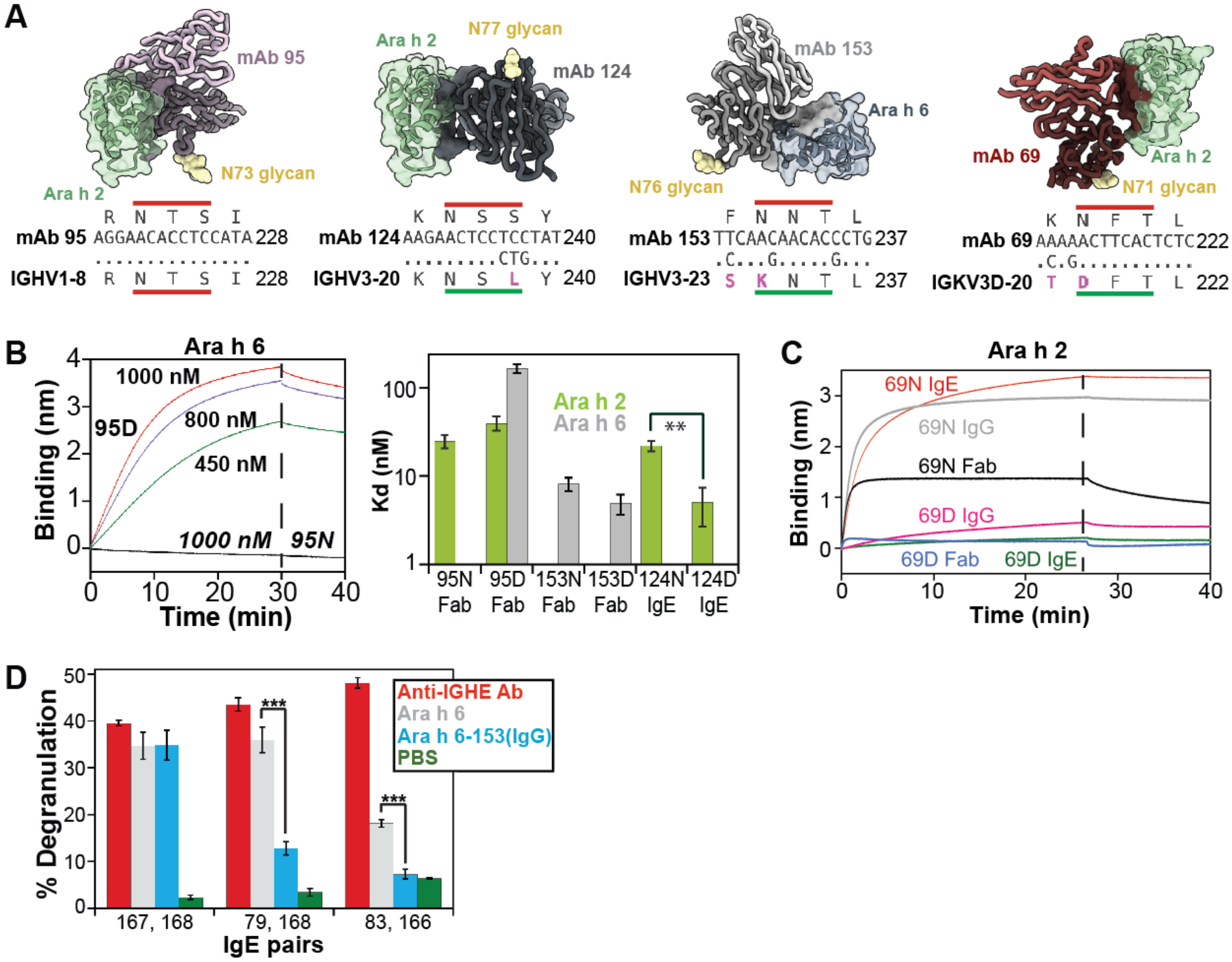


**Fig. S8. Fab N-glycosylation is functional and 153-IgG blocks degranulation.** (**A**) N-glycosylation sites (red lines) in four nucleotide sequences are shown, while green lines show the absence of sites. Cryo-EM structures above the sequences have Ara h 2 in green, Ara h 6 in gray, and sugar groups in yellow. (**B**) Fab 95D binds Ara h 6 in addition to Ara h 2, but two other glycosylation mutants do not have increased binding breadth. One-way ANOVA was used to test for statistical significance of $K_d$ values between mAb isoforms ($p<0.01$ (**); $n = 2$ to 12). (**C**) MAb 69D is much weaker at binding Ara h 2 when tested as an IgG, IgE, or Fab. (**D**) Pre-mixing Ara h 6 with mAb 153-IgG partially blocked LAD2 degranulation in two cases where mAb 153 bound an overlapping IgE epitope (right), while not affecting degranulation in a control case (left). One-way ANOVA was used to test for statistical significance within each IgE pair when 153 IgG1 was absent or present ($p<0.001$ (***); $n = 2$ to 4).

| mAb | Donor/#_People | Ara h 2 (nm) | Ara h 6 (nm) | Ara h 2 binder | Ara h 6 binder |
| --- | --- | --- | --- | --- | --- |
| 68 | 4178 | 2.39 | N.D. | Yes | No |
| 80 | 4192 | 2.25 | N.D. | Yes | No |
| 81 | 4178 | 1.38 | N.D. | Yes | No |
| 82 | 4192 | 2.06 | N.D. | Yes | No |
| 84 | 4178 | 2.70 | N.D. | Yes | No |
| 86 | 18 people | 1.18 | N.D. | Yes | No |
| 87 | 4178 | 2.25 | N.D. | Yes | No |
| 90 | 15 people | 2.20 | N.D. | Yes | No |
| 93 | 5 people | 1.08 | N.D. | Yes | No |
| 94 | 15 people | 1.60 | N.D. | Yes | No |
| 95 | 8 people | 2.52 | N.D. | Yes | No |
| 97 | 4169 | 1.52 | N.D. | Yes | No |
| 98 | 4192 | 2.92 | N.D. | Yes | No |
| 101 | 22 people | 2.73 | N.D. | Yes | No |
| 104 | 2 people | 0.97 | N.D. | Yes | No |
| 105 | 4178 | 1.34 | N.D. | Yes | No |
| 123 | 6 people | 1.45 | N.D. | Yes | No |
| 124 | 4178 | 2.25 | N.D. | Yes | No |
| 133 | 15 people | 2.73 | N.D. | Yes | No |
| 135 | 12 people | 2.71 | N.D. | Yes | No |
| 137 | 12 people | 2.32 | N.D. | Yes | No |
| 138 | 21 people | 1.93 | N.D. | Yes | No |
| 139 | 4 people | 1.31 | N.D. | Yes | No |
| 140 | 2 people | 2.15 | N.D. | Yes | No |
| 141 | 5 people | 2.31 | N.D. | Yes | No |
| 142 | 2 people | 3.17 | N.D. | Yes | No |
| 144 | 7 people | 2.51 | N.D. | Yes | No |
| 148 | 6 people | 1.73 | N.D. | Yes | No |
| 154 | 3 people | 0.87 | N.D. | Yes | No |
| 156 | 13 people | 2.41 | N.D. | Yes | No |
| 158 | 5 people | 0.70 | N.D. | Yes | No |
| 159 | 11 people | 3.01 | N.D. | Yes | No |
| 160 | 4161 | 3.17 | N.D. | Yes | No |
| *D08* | 4129 | 2.05 | N.D. | Yes | No |
| *13T1* | 2 people | 3.45 | N.D. | Yes | No |
| 153 | 3 people | N.D. | 2.26 | No | Yes |
| 167 | 4384 | N.D. | 2.08 | No | Yes |
| 168 | 4162 | N.D. | 2.36 | No | Yes |

| mAb | Donor/#_People | Ara h 2 (nm) | Ara h 6 (nm) | Ara h 2 binder | Ara h 6 binder |
|---|---|---|---|---|---|
| 69 | 4168 | 2.82 | 3.10 | Yes | Yes |
| 70 | 4192 | 1.36 | 1.73 | Yes (IgG1 only) | Yes |
| 72 | 6 people | 2.24 | 1.51 | Yes | Yes |
| 73 | 21 people | 1.60 | 1.00 | Yes | Yes |
| 74 | 2 people | 1.93 | 0.42 | Yes | Yes (IgG1 only) |
| 79 | 4177 | 2.32 | 2.47 | Yes (IgG1 only) | Yes |
| 83 | 2 people | 2.46 | 2.68 | Yes | Yes |
| 85 | 2 people | 2.88 | 0.67 | Yes | Yes (IgG1 only) |
| 92 | 4168 | 1.73 | 1.00 | Yes | Yes |
| 99 | 2 people | 2.30 | 0.98 | Yes | Yes |
| 100 | 14 people | 1.21 | 0.76 | Yes | Yes |
| 125 | 4168 | 1.78 | 2.02 | Yes | Yes |
| 143 | 4132 | 2.14 | 2.25 | Yes | Yes |
| 145 | 3804 | 2.63 | 2.65 | Yes | Yes |
| 147 | 2 people | 2.91 | 2.29 | Yes | Yes |
| 151 | 15 people | 2.36 | 0.97 | Yes | Yes |
| 157 | 4161 | 2.60 | 3.31 | Yes | Yes |
| 166 | 23 people | 2.47 | 1.96 | Yes | Yes |
| *22S1* | Not found | 1.37 | 1.04 | Yes | Yes (IgG1 only) |

**Table S1. Purified IgG1 mAbs isolated from POISED participants fall into three binding groups.** Using BLI assays with 200 nM mAb, 33 mAbs were found to bind Ara h 2, three mAbs bound Ara h 6, and 18 mAbs bound both Ara h 2 and Ara h 6. Three previously studied mAbs (PA12P3D08 (D08), 13T1, and 22S1) (*16, 23*) were studied, but are not included in these final counts. “N.D” denotes not detectable binding. If these mAbs only bound as IgG1s, but not as monovalent Fabs, they are listed as “Yes (IgG1 only).” To determine if a mAb clone was private or public, single linkage clustering was done between the mAb cdr3 amino acid sequences and those of POISED participants (Hoh *et al.*, manuscript in preparation) with the same IGHV gene and >80% amino acid identity.

| **Map** | **Ara h 2 with Fabs 68, 74 and 124** | **Ara h 2 with Fabs 69, 72 and 90** | **Ara h 2 with Fabs 166, 84 and 95** | **Ara h 6 with Fabs 72 and 83** | **Ara h 6 with Fabs 79, 166 and 168** | **Ara h 6 with Fabs 70, 167 and 153** | **Ara h 2 with Fabs 22S1, 133 and 68** |
| --- | --- | --- | --- | --- | --- | --- | --- |
| EMDB | EMD-77812 | EMD-77814 | EMD-77834 | EMD-77816 | EMD-77818 | EMD-77827 | EMD-77829 |
| **Data collection and processing** | | | | | | | |
| Microscope | TFS Glacios 2 | TFS Glacios 2 | TFS Glacios | TFS Glacios 2 | TFS Glacios | TFS Glacios 2 | TFS Glacios 2 |
| Voltage (kV) | 200 | 200 | 200 | 200 | 200 | 200 | 200 |
| Detector | TFS Falcon 4 | TFS Falcon 4 | TFS Falcon 4 | TFS Falcon 4 | TFS Falcon 4 | TFS Falcon 4 | TFS Falcon 4 |
| Recording mode | Counting | Counting | Counting | Counting | Counting | Counting | Counting |
| Nominal magnification | 190,000x | 190,000x | 190,000x | 190,000x | 190,000x | 190,000x | 190,000x |
| Movie micrograph pixel size (Å) | 0.718 | 0.718 | 0.725 | 0.718 | 0.725 | 0.718 | 0.718 |
| Total dose ($e^-/Å^2$) | 60 | 60 | 57.2 | 60 | 57.9 | 60 | 59.4 |
| Number of movie micrographs | 4,443 | 8,811 | 1,754 | 3,627 | 2,854 | 10,604 | 4,013 |
| Number of molecular projection images in map | 85,486 | 70,433 | 36,190 | 104,603 | 50,780 | 134,116 | 20,686 |
| Symmetry | C1 | C1 | C1 | C1 | C1 | C1 | C1 |
| Map resolution (FSC 0.143; Å) | 3.2 | 3.6 | 3.6 | 4.1 | 3.4 | 3.9 | 6.1 |
| Map sharpening B-factor ($Å^2$) | -81.9 | -97.6 | -79.5 | -170.6 | -76.3 | -138.5 | -344.4 |
| **Structure Building and Validation** | | | | | | | |
| *Number of residues in deposited model* | | | | | | | |
| Amino acids | 778 | 787 | 774 | 548 | 765 | 780 | N/A |
| Carbohydrates | 1 NAG | 2 NAG | 2 NAG | | | 1 NAG | N/A |
| MolProbity score | 1.19 | 1.14 | 1.18 | 0.93 | 1.4 | 0.91 | N/A |
| Clashscore | 1.0 | 1.9 | 0.83 | 0.6 | 2.5 | 0.76 | N/A |
| EMRinger score | 3.4 | 2.1 | 2.3 | 2.5 | 2.9 | 1.15 | N/A |
| *RMSD from ideal* | | | | | | | |
| Bond length (Å) | 0.004 | 0.004 | 0.005 | 0.009 | 0.010 | 0.010 | N/A |
| Bond angles (˚) | 0.66 | 0.61 | 1.12 | 1.44 | 1.51 | 1.51 | N/A |
| *Ramachandran plot* | | | | | | | |
| Favored (%) | 94.1 | 96.9 | 93.5 | 96.5 | 94.5 | 97 | N/A |
| Allowed (%) | 5.9 | 3.1 | 6.5 | 3.5 | 5.5 | 3 | N/A |
| Outliers (%) | 0 | 0 | 0 | 0 | 0 | 0 | N/A |
| Side chain rotamer outliers (%) | 0.6 | 0.6 | 0 | 0 | 0 | 0 | N/A |
| PDB | 36SC | 36SF | 36TF | 36SH | 36SJ | 36SS | N/A |

**Table S2. Cryo-EM data collection, refinement and model building statistics.**

| mAb | Ara h 2 Kd (nM) | Ara h 2 SE | Ara h 6 Kd (nM) | Ara h 6 SE |
| --- | --- | --- | --- | --- |
| **176** | 65.28 | 5.49 | | |
| **74** | 10.70 | 1.68 | | |
| **84** | 29.50 | 3.70 | | |
| **177** | 8.57 | 1.01 | | |
| **69** | 14.82 | 2.03 | 36.67 | 2.61 |
| **83** | 7.68 | 3.44 | 22.26 | 2.14 |
| **68** | 21.04 | 2.45 | | |
| **95** | 20.80 | 1.84 | | |
| **90** | 3.45 | 0.43 | | |
| **166** | 5.50 | 1.24 | 8.64 | 1.02 |
| **72** | 16.23 | 3.38 | 41.43 | 6.87 |
| **100** | 20.44 | 2.03 | 47.25 | 6.56 |
| **171** | 32.33 | 1.85 | | |
| **124** | 114.65 | 13.82 | | |
| **79** | | | 33.24 | 3.53 |
| **153** | | | 8.20 | 1.39 |
| **167** | | | 44.52 | 10.58 |
| **168** | | | 8.34 | 1.22 |
| **70** | | | 165.00 | |

**Table S3. Ara h 2/Ara h 6 mAb affinities (by BLI).**
